# Potent neutralizing responses elicited by a two-tryptophan-engineered Lassa virus vaccine

**DOI:** 10.64898/2026.12.27.777051

**Authors:** Li Ou, Caleb R. Carr, Cheng Cheng, Sue Chong, Nicholas C. Morano, Andrea Biju, Fabiana Bahna, Tatsiana Bylund, Audrey Carson, Ezra Gordon, Ross Fulton, Mark Hayes, Seetha M. Mannepalli, Reda Rawi, John Ruedas, Stephen D. Schmidt, Tyler Stephens, Maple Wang, Yongping Yang, Baoshan Zhang, Daniel C. Douek, Daryl C. Drummond, Yicheng Guo, Ken McCormack, Leonid Serebryannyy, Yaroslav Tsybovsky, Jesse D. Bloom, David D. Ho, Yaoxing Huang, Theodore C. Pierson, Lawrence Shapiro, Zizhang Sheng, Peter D. Kwong, Tongqing Zhou

**Author notes:** These authors contributed equally (Li Ou, Caleb R. Carr, Cheng Cheng, Sue Chong, Nicholas C. Morano). Correspondence (PDK); (TZ).

## Abstract

Vaccines against Lassa virus (LASV) have failed to induce potent LASV-neutralizing responses. To address this deficiency, we designed and evaluated mRNA-delivered immunogens for their ability to induce LASV neutralization. We found membrane-bound wildtype LASV-glycoprotein complex (GPC) trimers induced superior neutralizing responses versus stabilized or soluble immunogens. Further engineering of the membrane-bound GPC with V5W and F434W (2W) mutations showed increased recognition by neutralizing antibodies and, when used to vaccinate guinea pigs, induced neutralization with titers averaging >10,000 ID_50_ against pseudoviruses expressing GPCs from multiple LASV strains. The cryo-EM structure of the 2W-engineered immunogen revealed a similar overall ectodomain, but transmembrane helices that differed from wildtype or ARN75039-bound conformations. LASV-inhibition assessment confirmed 2W-ectodomain similarities and 2W-transmembrane differences. Importantly, deep mutational scanning revealed that the 2W-engineered immunogen induced neutralization targeting glycine-160, a response which correlated with potent neutralization and was not observed with soluble GPC-induced responses. These results define a LASV vaccine that induces potent neutralization.

**Highlights:**

- An mRNA-delivered membrane-bound V5W/F434W (2W)-engineered LASV GPC immunogen that induces broad and potent neutralization of LASV in guinea pigs – with geometric mean titers against the Josiah strain of ∼10,000 ID_50_
- Cryo-EM structure of the 2W-engineered LASV GPC immunogen demonstrates overall ectodomain similarity with altered orientation of transmembrane helices
- LASV-inhibition assessment confirms that 2W ectodomain is recognized similarly by neutralizing antibodies but different in the MPER-TM region recognized by ARN inhibitors
- Deep mutational scanning reveals that 2W-engineered GPC induces neutralizing responses targeting an epitope centered on residue glycine-160, a type of targeting that correlated with potent neutralization and was not observed in responses induced by soluble GPC immunization

## Introduction

Lassa virus (LASV) is a member of the Arenaviridae family and the causative agent of Lassa fever, an acute viral hemorrhagic illness endemic to several West African countries, with a reported seroprevalence of 8-52% in endemic regions.^1^ An estimated 100,000-500,000 cases and 5,000 deaths are reported per year,^2,3^ and LASV infection occurs primarily through spill-over from LASV-infected rodents, although human-to-human transmission occurs.^4–6^ Virus entry is facilitated by the LASV surface glycoprotein complex (GPC). The mature GPC is composed of three polypeptides: a stably associated signal peptide (SSP) and two subunits, GP1 and GP2, formed from cleavage by subtilisin Kexin isozyme-1/site-1 protease of the initially expressed viral envelope precursor.^7,8^ The GP1 subunit contains residues that interact with receptors, matriglycan on α-dystroglycan -at the cell surface^9^ and lysosome-associated membrane protein 1 (LAMP1) -in the endosome,^10^ while GP2 comprises the membrane-fusion machinery for this class-1 entry machine. The cryo-EM structures of full length, mature trimeric LASV GPC has been reported, in complex with matriglycan receptor^11^ and with ARN inhibitors.^12^

Neutralizing antibodies isolated from LASV-infected survivors have been shown to recognize much of the exposed surface of the LASV GPC, the only viral antigen on the LASV surface.^13–15^ Protection from LASV challenge by passive transfer of individual antibodies or cocktails of antibodies has been demonstrated in both guinea pigs and non-human primates.^16–18^ Despite such antibody efficacy, neutralizing responses in LASV-infected survivors are only sporadically observed.^19^ Neutralizing responses have been difficult to induce by vaccination^20–22^. Indeed, although being highly protective in animal models and inducing high titer binding, most LASV vaccines do not induce measurable LASV neutralization.^20,22–30^ For example, an mRNA-delivered wild-type membrane-associated GPC is protective in a guinea pig model though apparently without neutralizing antibody.^21^

Weak neutralization, however, has been observed in constructs in which the LASV GPC is displayed on viral particles, such as with replicating VSV vectors.^23,24,31,32^ Weak neutralization has also been observed from nanoparticle-displayed soluble GPC trimers.^33^ Could potent LASV neutralization be induced? In the current study, we sought to answer this question using antibody-guided structure-based vaccine design and mRNA-delivered immunogens. Specifically, we assessed responses induced by various forms of mRNA-delivered LASV GPCs and designed altered immunogens that we tested for expression and cell-surface recognition by LASV-neutralizing antibodies. For the leading candidate, a double-tryptophan immunogen with V5W and F434W substitutions (2W) in the GPC, we performed guinea pig immunizations, analyzed immunogen structure by cryo-EM, identified sites of structural change, and carried out pseudovirus deep mutational scanning to define neutralization-targeted regions. We observed LASV-neutralizing titers averaging >10,000 ID_50_, after three immunizations, demonstrating for the first time the ability of an mRNA-delivered 2W-GPC immunogen to induce potent LASV neutralization.

## Results

### Membrane-bound wild-type LASV-GPC trimer induces superior neutralizing responses versus stabilized, soluble, or mutated forms

To assess whether mRNA delivery of LASV-GPC could induce responses that neutralized LASV, we immunized guinea pigs with lipid nanoparticle (LNP)-formulated mRNAs encoding different GPC constructs. Vaccine-elicited antibody responses were compared with those elicited by a soluble prefusion-stabilized GPC trimer, which we had previously shown could induce modest neutralization of the Josiah strain, after repeated boosts.^33^ The mRNA-encoded GPC trimers had either the wild-type cleavage site or an arginine-optimized version between GPC subunits (RRLL versus RRRR).^34^ We also tested membrane-bound full-length and solubilized versions of the ectodomain stabilized by a C-terminal trimerization domain (**Fig. 1a**).

**Fig. 1.**
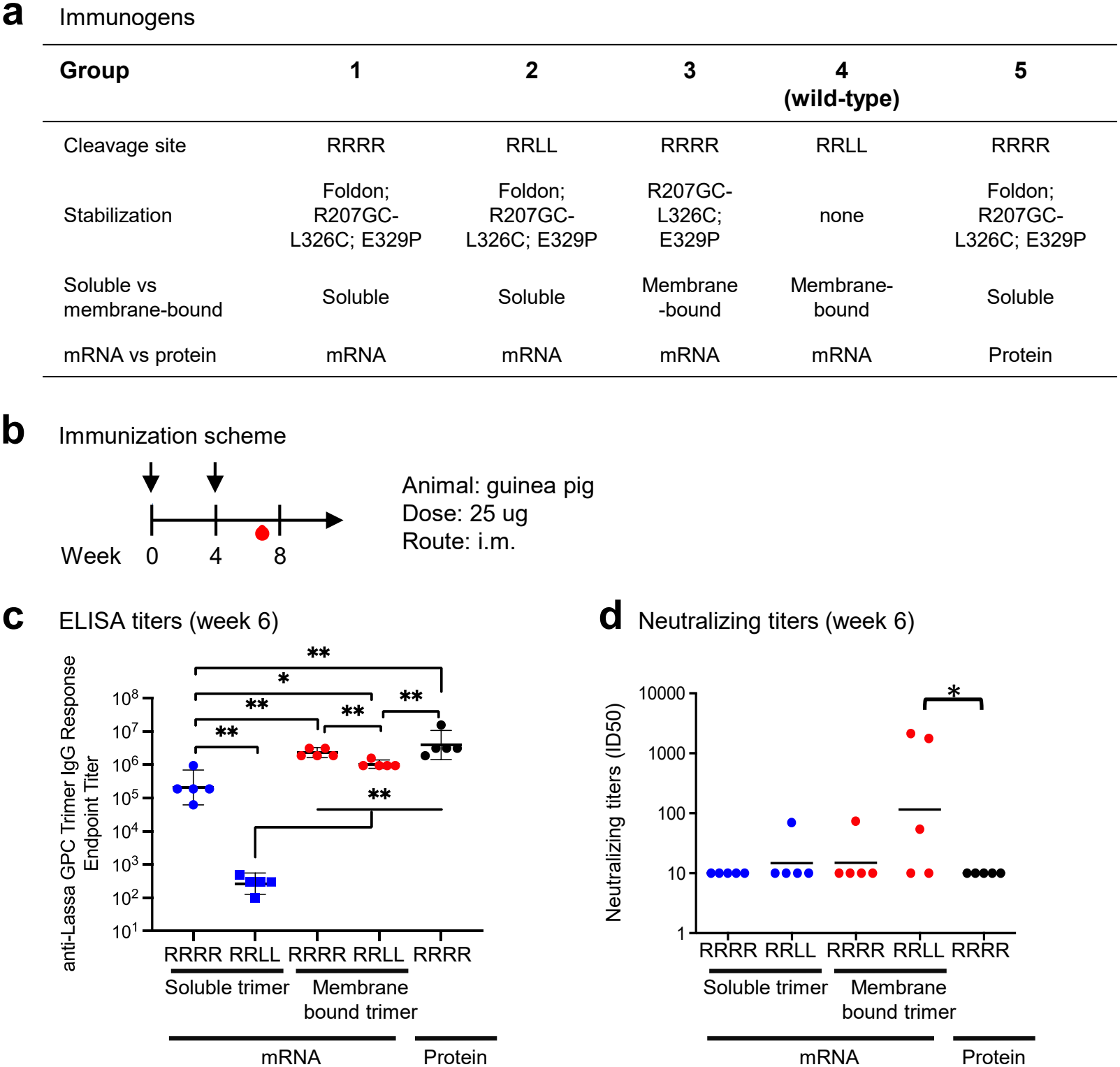
Membrane-bound wild-type LASV-GPC trimer induces superior neutralizing responses versus stabilized, soluble, or mutated forms. **a**, LASV GPC trimer immunogens for 5-group guinea pig study. **b**, Guinea pigs immunization scheme. **c**, Binding antibody responses to soluble stabilized GPC trimer were measured by ELISA. **d**, Week 6 LASV pseudovirus neutralization titers per group.

Intramuscular immunizations (I.M.) were performed at weeks 0 and 4, with 25 µg of either soluble adjuvanted trimer or with 25 µg of mRNA-LNP and responses were assessed at week 6 (**Fig. 1b and Extended Data Fig. 1**). Titers of GPC-binding antibodies were measured by ELISA. The response to the adjuvanted soluble trimer was the highest, followed by membrane-bound mRNA trimers (either RRRR or RRLL), and the significantly lower responses for mRNA-encoded soluble trimers, especially the RRLL version (**Fig. 1c**). Despite only inducing moderate ELISA titers, when assessed by pseudotyped LASV for neutralization (see methods), two of the guinea pigs immunized with mRNA-encoding wild-type GPC trimers had neutralizing responses of over 1000 ID_50_, a third guinea pig had titers of ∼50 while two others were too low to be measured (i.e., less than 10 ID_50_). Overall, neutralizing titers from the wild-type mRNA-encoded GPC trimer were significantly higher than those elicited by the soluble prefusion-stabilized GPC trimer, which had been one of the more promising immunogens thus far identified.^33^ Notably, geometric mean titers for the mRNA-encoded wild-type GPC trimer were ∼100 ID_50_ after only two immunizations (**Fig. 1d**).^13^

### A V5W, F434W (2W)-engineered LASV GPC immunogen elicits broad and potent neutralization against LASV in guinea pigs

In light of the neutralization induced by the mRNA-encoded wildtype GPC trimer, we asked whether we could improve the response further with structure-based design. To enhance the folding of the transmembrane signal peptide, we replaced the valine at residue position 5 in the transmembrane alpha-helical kink with a larger hydrophobic residue to enable this region to be more effectively retained in the membrane. We also tested the impact of cavity-filling mutations including an F434W substitution that more fully filled the space around the three-fold axis in the transmembrane region. We transiently expressed over 50 designed LASV GPC immunogens and assessed cell-surface recognition by four LASV-neutralizing antibodies (8.9F, 8.11G, 19.7E, and 37.7H, previously identified from LASV-infected donors)^19^ (**Figs. 2a and S1**). We observed that the V5W and F434W mutations, either individually or together, yielded among the top ELISA titers (**Fig. 2b**). These results suggested the V5W/F434W variant, which we refer to subsequently as ‘2W’, might yield improved responses.

**Fig. 2.**
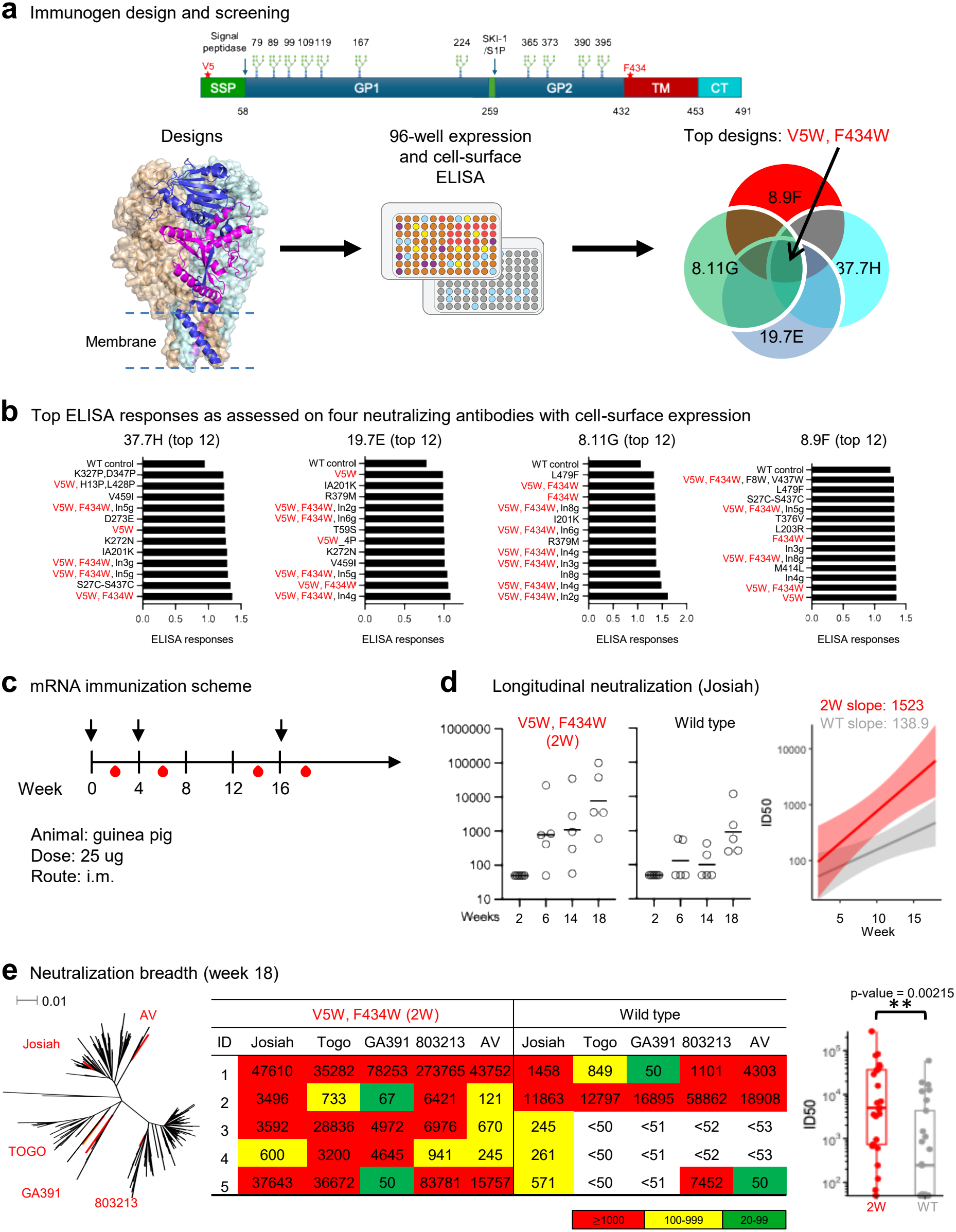
A V5W, F434W (2W)-engineered LASV GPC immunogen elicits broad and potent neutralizing responses against LASV in guinea pigs. **a**, Immunogen engineering involved 96-well expression, cell-surface ELISA, and antigenic profiling. **b**, Top-12 performing variants were identified by cell-surface ELISA with four neutralizing antibodies. V5W and F434W containing variants highlighted in red. **c**, Immunization scheme. Guinea pigs were immunized intramuscularly with 25 µg doses at weeks 0, 4, and 16. **d**, Neutralizing antibody titers against the Josiah strain of LASV were measured at weeks 2, 6, 14 and 18. **e**, Week 18 sera was evaluated for neutralization on diverse LASV strains. Left panel displays the LASV phylogenetic tree with tested strains highlighted in red and labeled; middle panel shows ID₅₀ titers; far right panel provides an overall summary, with p-value (0.00215) calculated by Mann-Whitney U test.

To assess induced responses, we immunized guinea pigs at weeks 0, 4, and 16 with mRNA-LNP encoding the membrane-bound 2W and wildtype GPC trimers and quantified neutralizing titers at weeks 2, 6, 14, and 18 using replication-incompetent lentiviral and/or VSV-ΔG particles pseudotyped with GPCs of different LASV strains (hereafter referred to as pseudotyped viruses, see Methods) (**Fig. 2c**). ELISA responses for 2W were ∼5-fold elevated versus wildtype at weeks 2 and 6, but not substantially higher at other time points (**Extended Data Fig. 2**). Despite similar ELISA responses, mRNA-LNP encoding 2W-engineered GPC elicited geometric mean neutralization titers against the pseudotyped autologous Josiah strain that were almost 10-fold higher than those elicited by mRNA-LNP encoding wild-type GPC (**Fig. 2d**). When assessed against a panel of pseudotyped LASV strains (803213, AV, GA391, Josiah, and Togo), the 2W-immunized week 18 sera neutralized all tested strains significantly better than wildtype sera, with average 2W-induced titers exceeding 10,000 ID_50_ (**Fig. 2e**).

Overall, we observed the 2W-engineered LASV GPC immunogen to elicit potent and broad neutralizing responses against pseudotyped LASV in guinea pigs after three immunizations.

### Cryo-EM structure of V5W, F434W (2W)-engineered LASV GPC immunogen demonstrates altered transmembrane helices

To understand the impact of the 2W-engineered alterations to the structure of the LASV GPC immunogen, we expressed the membrane-bound immunogen, and complexed with 37.2D antibody, to which an HR3c protease site had been introduced in antibody-hinge region, captured the complex on protein A resin, and then used on-column cleavage to obtain the purified detergent-solubilized 2W GPC trimer complexed to 37.2D antigen-binding fragment (Fab) (see methods). We flash-froze the purified complex on graphene oxide grids and collected single-particle data on a Titan Krios. Using 99,169 particles, we obtained a 2.49 Å reconstruction (**Extended Data Fig. 3 and Extended Data Table 2**).

Overall, map density was generally excellent throughout the entire GPC trimer and the 37.2D antibody variable domains, but not the 37.2D antibody-constant regions (**Fig 3a**). For residue 5W, we observed good backbone electron density, but little sidechain density beyond the Cβ atom, with the indole side chain mostly out of density; we note that this lack of density may related to difference between the detergent-extracted micelle and a membrane; by contrast, for residue 434W, side chain density fully covered the indole ring (**Fig. 3a, insets**). Structural comparison of the 2W structure with the recently updated coordinates of wildtype membrane-bound LASV GPC (PDB: 9MJ1) revealed 2W and wildtype structures around residues 5 and 434 to be highly similar (**Fig. 3b and 3c**). Overall, the Cα root-mean-square deviation (RMSD) between 2W and wildtype was 0.84 Å, while the ectodomain and TM regions differed by 0.38 Å and 1.28 Å, respectively. When per-residue Cα displacements were analyzed, two ectodomain surface loops, at residues 204-208 and residues 269-274 showed differences of 2-4 Å (**Extended Data Fig. 4**); notably, the epitope of antibody 37.2D (present in 2W structure and not in wildtype structure) was highly similar, suggesting observed differences did not relate to antibody-induced changes, but rather alterations in flexible surface loops. We did see, however, several Cα differences of ∼1-2 Å in the cytoplasmic proximal region of the SSP (**Extended Data Fig. 4**).

**Fig. 3.**
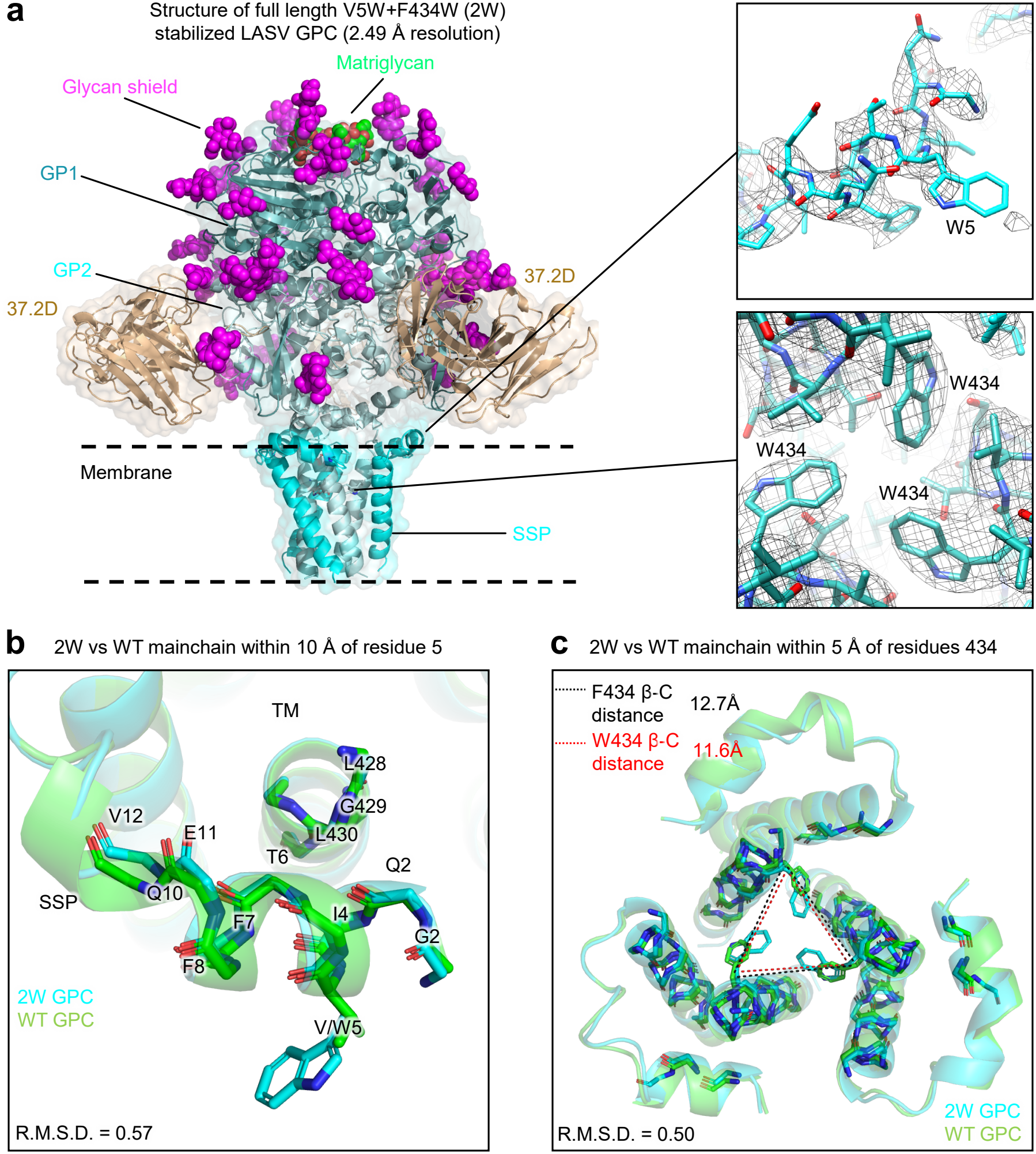
Cryo-EM structure of 2W-engineered LASV GPC immunogen demonstrates overall ectodomain similarity and altered transmembrane (TM) region. **a,** CryoEM structure of full length V5W, F434W-stabilized LASV GPC bound to 37.2D antibody, with the positions of 5W and W434. No density is observed for W5 side chain, which is located at the top of the lipid micelle. **b**, Structural alignment of all residues within 10A of one W5 residue shows structural similarity with low RMSD. **c**, Structural alignment of all residues within 10A of the three W434 residues, shows structural similarity with low RMSD, but altered distanced between the 434 beta carbons from each helix. See also Supplementary Table 1 and Supplementary Figs. 3 and 4.

### TM-helix conformation of 2W GPC is distinct from wildtype and ARN75039-bound conformations

To more precisely determine the impact of 2W on the structural changes, we analyzed in greater detail the conformation of helices in the TM region. Overall, the TM region of the LASV trimer has six TM-spanning helices, corresponding to an N-terminal stable signal peptide (SSP) and a C-terminal TM helix, from each of the three protomers of the GPC trimer.^11^ The orientations of helices have been shown to be impacted by drugs targeting a membrane-proximal pocket/TM pocket such as ARN75039,^12,35^ and it has been reported that the SSP may be triggered by pH to induce conformational change.^36,37^ In addition to the comparison of 2W and wildtype LASV GPC, we also compared the ARN75039-bound structure (PDB: 9MHE).^12^

Specifically, we superimposed the SSP from one protomer and calculated per-residue RMSDs (**Fig. 4a, b**). Overall, the conformation of SSP/TM helices was more distinct in 2W than in wildtype, with 2W RMSDs roughly 50% higher (**Fig. 4c**). While subtle, changes in TM regions were roughly 3-fold higher than the average ectodomain RMSD, these structural alignments indicate 2W to induce a conformation in the TM region distinct from wild-type and ARN75039-bound conformations – with the magnitude of the 2W conformational difference approximately 50% higher than that of the wildtype-ARN75039 difference.

**Fig. 4.**
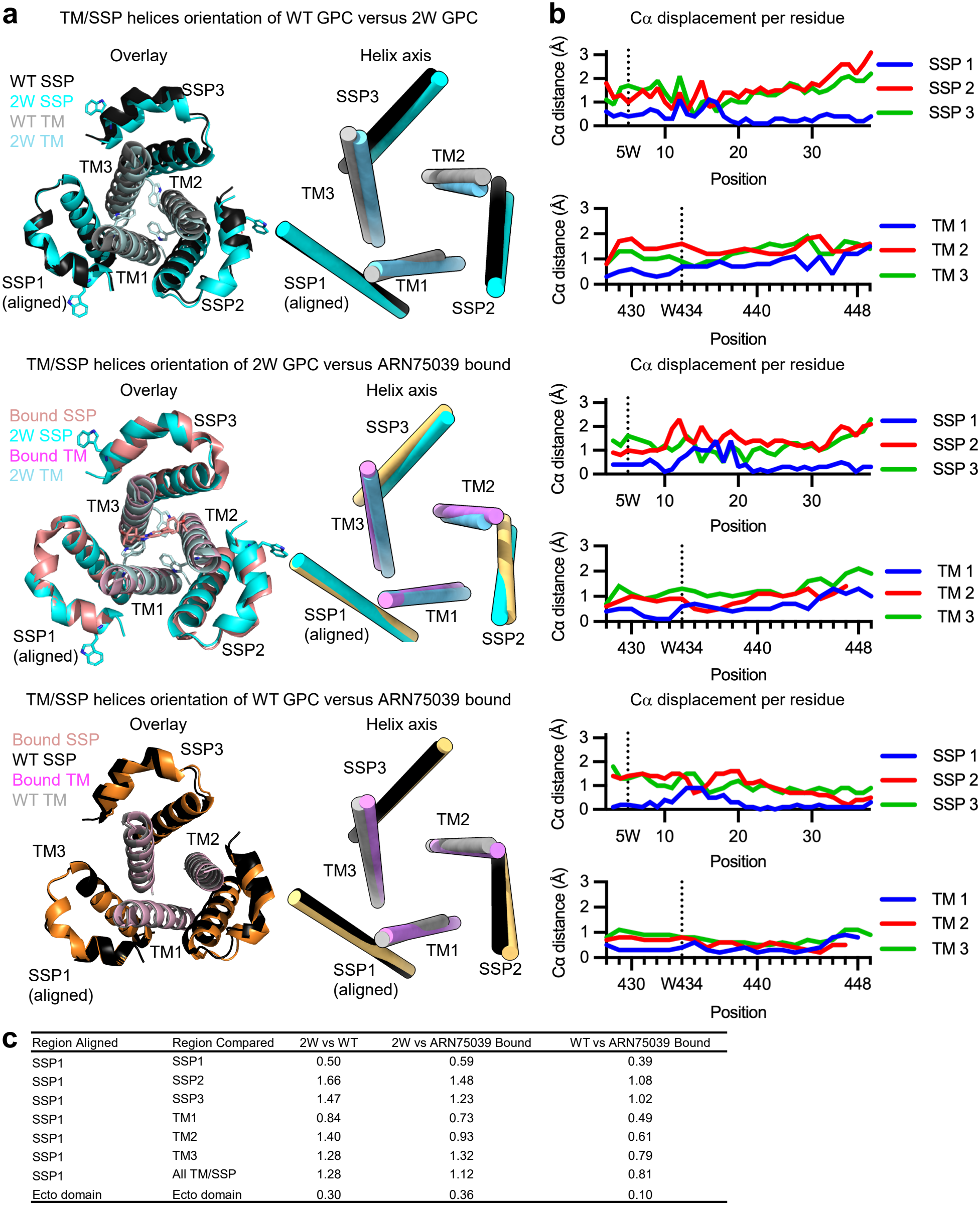
TM-helix conformation of 2W GPC is distinct from wildtype and ARN75039-bound conformations. **a**, Pairwise structural analysis and helix axis alignments of three GPC structures showing alteration of helix axis between all three structures. Structures shown are all aligned to 1 SP domain (indicated with arrow). **b**, Per carbon displacement of alpha carbons of each indicated side chain when TM/SSP domains of all three structure are aligned to the same SSP shows WT and ARN75039 are more similar to each other than to 2W. **c**, Summary of R.M.S.D. values for comparisons of 2W, WT and ARN75039 bound GPC structures. See also Supplementary Table 1 and Supplementary Figs. 3 and 4.

### 2W functional assessment and cell-surface residence

To provide insight into the functional impact of the 2W alterations, we altered the wildtype LASV pseudovirus to incorporate the 2W (5W and 434W) modifications and assessed entry. The 2W pseudovirus was active for LASV entry, though 285-fold less efficient than wildtype pseudovirus; increasing the amount of virus, however, enabled measurements of 2W-LASV entry (**Extended Data Fig. 5**).

To provide additional insight into the functional impact of 2W, we assessed inhibition by neutralizing antibodies targeting the ectodomain as well as by neutralizing ARN compounds targeting the membrane-proximal external region (MPER)-TM region. For neutralizing antibodies, we chose 12.1F, 37.2G, and 37.7H. Assessment of the inhibition of these antibodies on 2W versus wildtype pseudoviruses revealed extremely similar IC_50_s for all three antibodies between 2W and wildtype (**Fig. 5a**). For ARN compounds, we chose ARN-74618 and ARN-75039;^35^ inhibition by these compounds on 2W versus wildtype revealed significantly higher fold-differences between 2W and wildtype. In contrast to highly similar IC_50_ values of the ectodomain-targeting antibodies, the two MPER/TM inhibitors showed substantial differences between wild-type and 2W (**Fig. 5b**). The IC_50_ of ARN-75039 increased 4.6-fold, from 0.499 nM for wild-type GPC to 2.27 nM for 2W-GPC, whereas the IC_50_ of ARN-74618 was approximately 30-fold lower for 2W-GPC than for wild-type GPC (0.0530 versus 1.56 nM). Together with the 1.28 Å RMSD between the wild-type and 2W TM regions, these shifts were consistent with chemotype-selective remodeling of the inhibitor-binding pocket. Overall, these inhibition assessments of LASV suggested that the 2W and wildtype ectodomains were recognized similarly by neutralizing antibodies, and more different in the MPER-TM region recognized by ARN inhibitors.

**Fig. 5.**
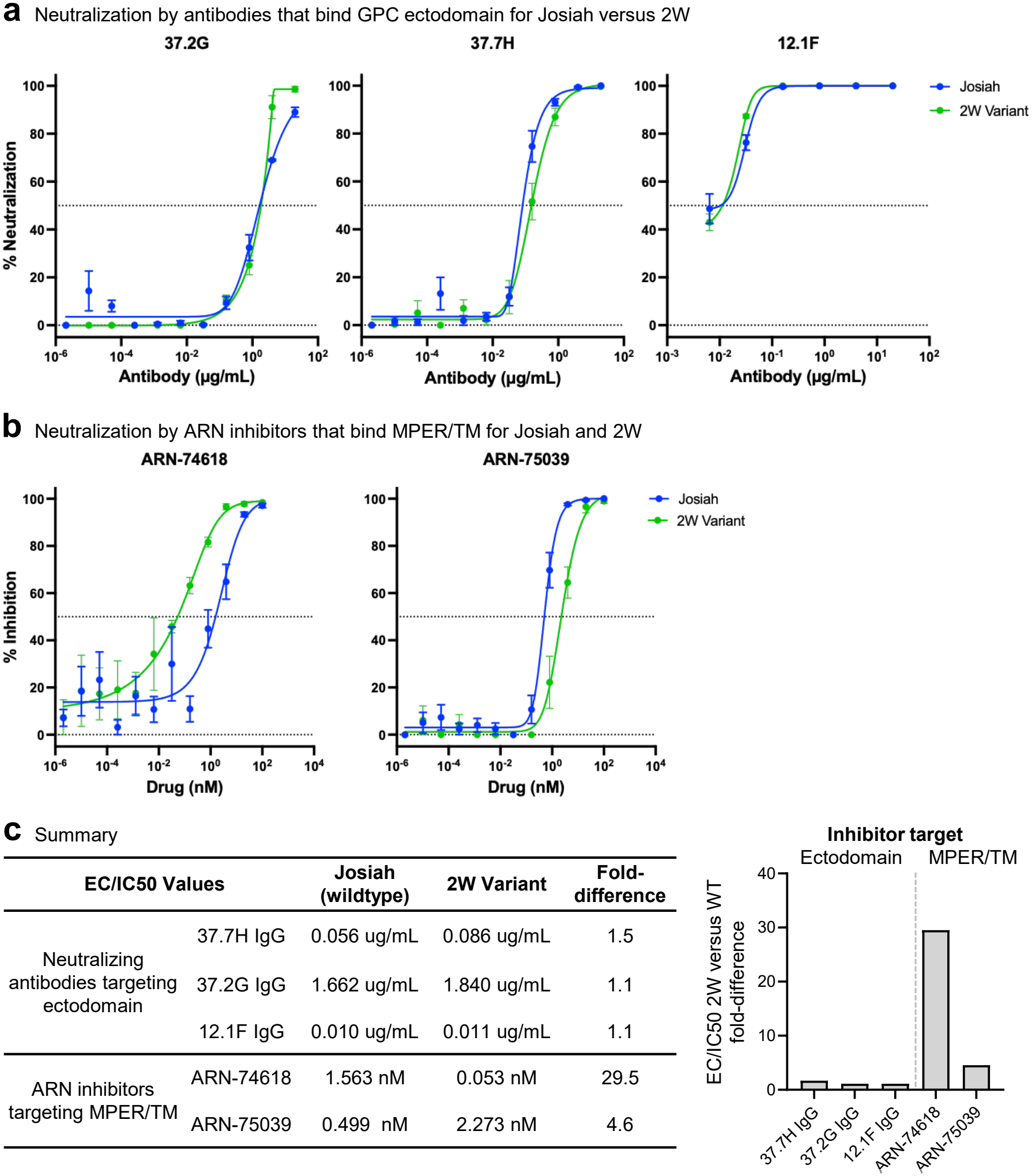
Inhibition assessment of LASV indicates 2W to be similar in ectodomain recognized by neutralizing antibodies, but different in the MPER-TM region recognized by ARN inhibitors. **a**, Neutralization by antibodies that bind GPC ectodomain for Josiah versus 2W. **b**, Neutralization by ARN inhibitors that bind TM/MPER for Josiah and 2W. The opposite directional SAR observed for ARN-75039 and ARN-74618 against the 2W-engineered GPC reflects their fundamentally different binding mechanisms within the same TM binding pocket. Previous structural and SAR work established that this pocket accommodates multiple chemical scaffolds through pharmacophore-hopping: the piperazinone series (Plewe et al., 2019) and the imidazopyridine/benzimidazole series (Plewe et al., 2021) both achieve potent broad-spectrum activity through distinct geometric mechanisms. ARN-75039, an imidazopyridine, achieves potency through aromatic π-stacking with the conserved Tyr419 triad, supplemented by hydrogen bonding with Arg422 (Katz et al.). This binding mode requires precise aromatic-stacking geometry. ARN-74618, a piperazinone, achieves potency through a mechanistically distinct interaction pattern that is differentially sensitive to transmembrane helix geometry. The 2W mutations (V5W and F434W) alter the conformation of transmembrane helices, as demonstrated by cryo-EM structural analysis showing 1.28 Å root-mean-square-deviation (RMSD) difference in the TM region between 2W and wildtype GPC. This altered TM helix architecture is deleterious for ARN-75039 binding (4.6-fold loss), likely due to disruption of the precise aromatic-stacking geometry required for imidazopyridine-Tyr419 complementarity. Conversely, the same TM reorientation dramatically improves ARN-74618 binding (30-fold gain), suggesting that the piperazinone binding mode is optimized by the altered helix geometry. **c**, Summary of inhibition (left) and bar graph (right) separating ectodomain and MPER/TM directed inhibitors. See also Supplementary Fig. 5.

To understand how alterations in the SSP could produce such a pronounced effect on neutralization, we tested whether the subtle structural differences observed might nevertheless affect the duration of surface residence, for example by enhancing SSP stability or delaying pH-triggered activation. We therefore used the tertiary-reactive 37.7H antibody and the quaternary-reactive 8.9F antibody to assess the surface residence time of membrane-bound GPCs (LASV-wildtype GPC and LASV 2W-GPC); membrane-bound wildtype Lymphocytic choriomeningitis virus (LCMV) GPC was included as a negative control (**Fig. 6a,b**). Overall, we observed no significant difference in surface residence over time between wildtype and 2W-engineered GPC (**Extended Data Fig. 6C**).

**Fig. 6.**
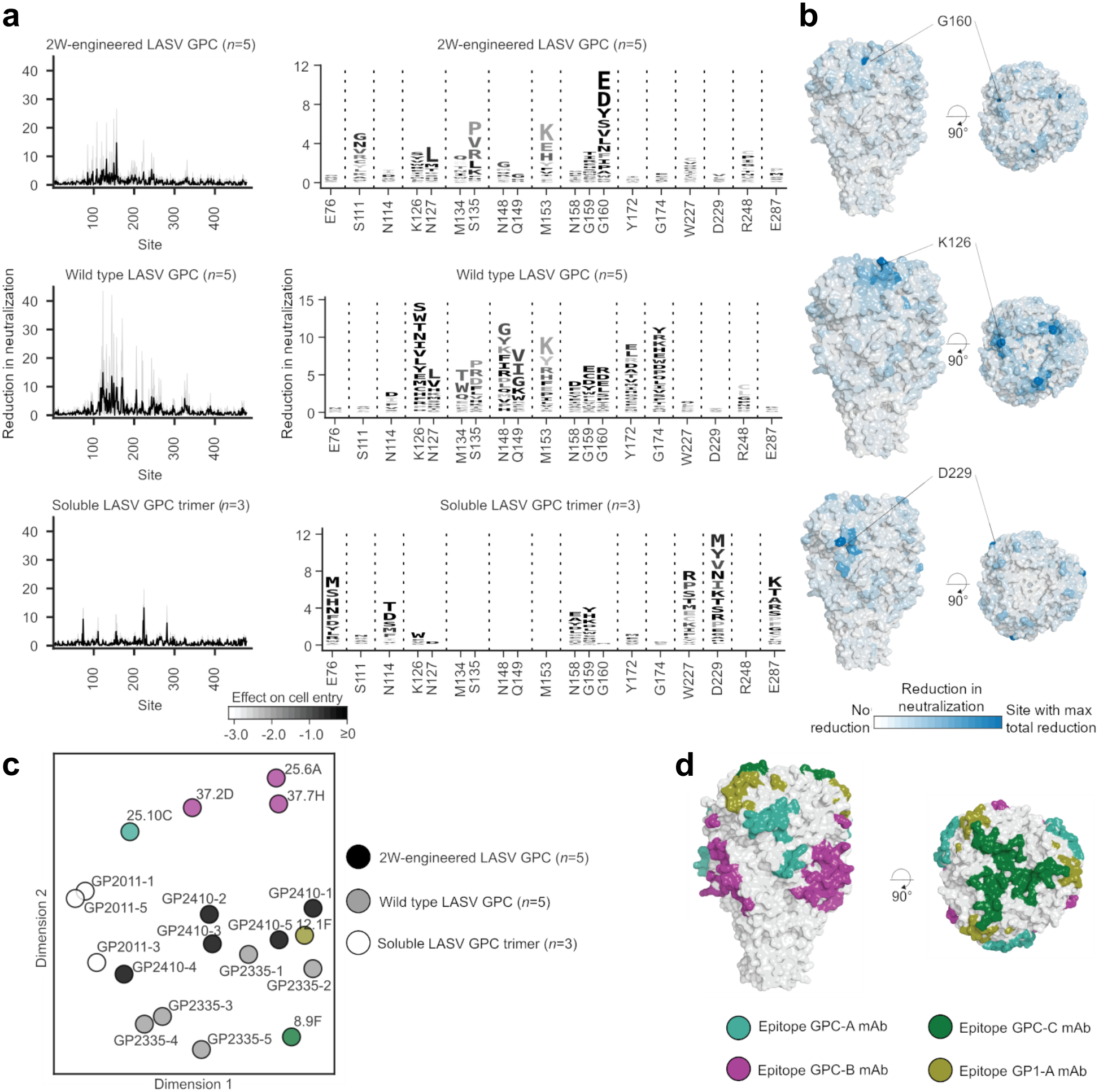
2W-engineered LASV GPC induces neutralizing antibodies that target distinct epitopes from that of antibodies induced by soluble stabilized GPC immunization. **a**, Sites in GPC where mutations reduce neutralization by polyclonal guinea pig serum antibodies elicited by different immunogens, as measured by pseudovirus deep mutational scanning. Line plots on the left show site summed reduction in neutralization caused by all mutations at each site. Individual guinea pig sera samples are shown by the gray lines and the mean is shown in black. The number of samples in each group is shown in the plot titles. The logo plots at right show the effects of individual mutations at the sites that most strongly impact neutralization, with the height of each letter proportional to the reduction in neutralization caused by that mutation. Letters are colored by how the mutations affect GPC-mediated cell entry in the absence of antibody, with mutations that impair entry shown in lighter gray. See https://dms-vep.org/LASV_Josiah_GP_DMS_Columbia_VRC_sera/htmls/sera_group_averages_faceted.html for an interactive version of this plot. **b**, Surface representation of Lassa GPC (PDB: 7PUY) colored by mean effect of mutations at each site on serum antibody neutralization for each immunogen group. Blue indicates the site where mutations cause the most reduction in neutralization for that immunogen group, and white indicates sites where mutations have no effect. **c**, Multidimensional scaling projections of the deep mutational scanning data shown in panel A. Individual guinea pig sera from each immunogen group are displayed along with six monoclonal antibodies, so that the profiles with similar mutations are drawn closer to each other. The monoclonal antibodies were previously characterized by deep mutational scanning in Carr et al. [PMCID: PMC11390330] and are colored by epitope classification described in Robinson et al. [PMCID: PMC4866400], and shown in panel D. **d**, Epitopes for GPC-A (cyan), GPC-B (magenta), GPC-C (green) and GP1-A (yellow) antibodies are displayed on LASV trimer. See also Supplementary Fig. 7.

### 2W-engineered LASV GPC induces neutralizing antibodies that target distinct epitopes from those of antibodies induced by soluble stabilized GPC immunization

As 2W-engineered and wildtype GPCs seemed to only have small structural differences, with functional assessments identifying greater differences in MPER-TM regions, we decided to assess directly the elicited neutralizing serum, to investigate directly differences in induced neutralization. Specifically, we used pseudovirus deep mutational scanning to measure how GPC mutations affect neutralizing serum responses induced by immunization of guinea pigs. Overall, we assessed the five guinea pigs from the 2W group, five guinea pigs from the wildtype group, and three guinea pigs previously immunized repeatedly with soluble prefusion stabilized GPCs in trimers and trimer-nanoparticle formats.^33^ With each of these 13 guinea pigs, deep mutational scanning quantified the effect of each GPC mutation on serum neutralization of pseudovirus. The mutations that reduced neutralization by the 2W and wildtype groups were largely similar, though in the 2W group, neutralization was most impacted by mutations at residue 160, whereas in the wildtype, neutralization was most impacted by mutations closer to the apex, such as at residue K126 (**Fig. 6a**). By contrast, the neutralizing response induced by soluble trimer/trimer-nanoparticles was more similar to the GPC-A-identified site of vulnerability, with the neutralization focused on residue D229 (**Fig. 6a-d**).

Notably, when we analyzed the effects of mutations on neutralization by sera from individual guinea pigs, we observed a characteristic response at residue glycine 160, a site not strongly targeted by the neutralizing responses induced by soluble immunogens. This Gly160 signature correlated with potent and broad neutralization, as it was present in the four most potent/broad responders in the 2W group (all except animal 4) and also present in the two most potent/broad responders of the wildtype group (animals 1 and 2) but not in any of the other animals, all of which had less potent responses.

These findings implicate that Gly160 is critical in the recognition of vaccine-elicited antibody responses, suggesting that Gly160 may either constitute a direct component of the antibody epitope or influence antibody binding indirectly through local or allosteric effects on GPC conformation. Overall, deep mutational scanning suggested that the 2W-engineered GPC immunization induced neutralization targeted Gly160, and that this specificity correlated with neutralization potency, although we don’t identify the actual epitope that allosteric effects are possible.

## Discussion

The induction of potent serum neutralizing responses against diverse LASV has been a long-sought vaccine goal. Although multiple vaccine platforms have elicited robust cellular and humoral responses against LASV, potent serum neutralization, a traditional benchmark of vaccine efficacy, has been elusive;^38^ even repeated immunizations with VLPs or stabilized GPC trimers displayed on nanoparticles produce little to no measurable neutralizing activity.^31,33,39–41^ Thus, the induction in serum of LASV-neutralizing titers exceeding 10,000 ID_50_ against multiple LASV strains may represent a paradigm shift – achieving this long-sought benchmark in a standard vaccine-test species after just three immunizations of a mRNA-formatted 2W-engineered LASV-GPC trimer.

Difficulty in inducing broad and high titer serum neutralization has been attributed to both the extensive viral diversity and the high glycan coverage of the LASV envelope. Among viral pathogens responsibility for significant human disease, the LASV envelope is second in glycan content only to that of HIV-1, where a glycan shield shelters much of the envelope surface from antibody recognition.^11,42–44^ Coincidently, broad and high titer serum neutralization responses – also long-sought by the HIV-1 vaccine field – have been reported earlier this year against HIV-1 by a trio of groups.^45–47^ As with HIV, many challenges remain before an effective LASV vaccine is achieved in humans; achieving broad and high titer serum neutralization responses fundamentally changes the landscape of LASV vaccine development, expanding the field beyond its historical reliance on T cell-mediated protection. We note in this context that breadth was assessed against only five diverse LASV strains, a panel that may not fully capture strain-dependent variation in neutralization sensitivity; before undertaking characterization of neutralization with larger panels, however, it may be prudent to evaluate the immunogenicity of additional contemporary LASV isolates, including strains that currently predominate in circulation.

The potent neutralization elicited by mRNA-LNP encoding the 2W-engineered GPC contrasts with findings from Ronk *et al*., in which mRNA-delivered wildtype LASV GPC failed to induce neutralization sufficient to even reach an IC_50_.^21^ Although the Ronk study used 10 µg/immunization, the magnitude of the difference observed with 2W suggested that the dose alone was unlikely to account for the outcome. Why then did the 2W-engineered immunogen induce such potent neutralizing activity?

One possibility is that enhanced expression of 2W (**Fig. 2B**), rather than increased cell-surface stability (**Extended Data Fig. 6**), improved antigen presentation and facilitated the development of neutralizing responses. If so, these findings suggest an expanded paradigm for structure-based vaccine design. Previous efforts have focused primarily on stabilizing viral glycoproteins in their prefusion conformations, as demonstrated for respiratory syncytial virus,^48^ parainfluenza viruses ^49^, and coronaviruses^50,51^. In contrast, the 2W mutation appears to enhance protein folding, a particularly relevant property for LASV GPC, whose maturation depends on the incorporation of an SSP. Consistent with this interpretation, 2W lead to higher surface titers *in vitro* and induced approximately five-fold higher ELISA titers than wild-type GPC immunized animals by week 2 *in vivo* (**Extended Data Fig. 2A**). Moreover week-2 ELISA titers correlated significantly with week-18 neutralization potency (**Extended Data Fig. 2C**), indicating early binding responses to be predictive of subsequent neutralizing activity.

In addition to this correlation, deep mutational scanning revealed that high responders generated neutralizing antibodies focused on Gly160, whereas low responders did not (**Extended Data Fig. 7**). High responders therefore exhibited both Gly160-focused neutralization and elevated week-2 ELISA titers, suggesting that the 2W immunogen preferentially promotes a specific antibody response that wild-type GPC induces only sporadically. This relationship between modest early differences and profound downstream neutralization outcomes mirrors observations in HIV-1 vaccine studies, where enhanced early germinal-center engagement by highly glycosylated Env trimers can dramatically influence neutralization breadth and potency.^52^ For both LASV and HIV-1, the proper presentation of the highly glycosylated envelope appears to be crucial for induction of high-titer neutralizing responses. It will be interesting to see if an engineered envelope - analogous to the 2W-engineered immunogen developed here - can succeed in inducing potent neutralization against other Arenavirus family members that infect and kill humans such as Junin, Machupo, Guanarito, Sabia, Chapare, and Lujo viruses.

## Acknowledgements.

We thank R. Diskin for sharing details of membrane-bound LASV GPC purification and cryo-EM grid freezing, M. Sastry, B. Shen, P. Tripathi, and members of the Structural Biology Core for assistance or design with GPC constructs, J. Stuckey for assistance with figures, and members of the Virology Laboratory, Vaccine Research Center, for discussions and comments on the manuscript. We are grateful to Dr. Jessica McCormick-Ell for the critical review of this manuscript. The work of C.R.C. and J.D.B. was supported in part by NIH/NIAID award U19AI181881. C.R.C. was supported by NIH/NIAID grant F30AI188777. J.D.B. is an Investigator of the Howard Hughes Medical Institute. Cryo-EM data collection was performed at the Columbia University Cryo-Electron Microscopy Center. This research was supported in part by the Vaccine Research Center of the National Institute of Allergy and Infectious Diseases, National Institutes of Health (NIH). The contributions of the NIH authors are considered Works of the United States Government. The findings and conclusions presented in this paper are those of the authors and do not necessarily reflect the views of the NIH or the U.S. Department of Health and Human Services.

## Author contributions

L.O., P.D.K., and T.Z. led the design of 2W construct and analysis of immunogenicity. C.R.C. and J.D.B. performed the pseudovirus deep mutational scanning and analyzed the resulting data. C.C. and T.C.P. led the guinea pig study and serological ELISA analysis. S.C., M.W., D.D.H., and Y.H. for VSV-pseudovirus neutralization and analysis. N.C.M., L. Shapiro, and P.D.K. carried out expression, structure determination, and analysis of 2W-engineered Lassa GPC. A.B. and A.C. performed ELISAs. F.B. and S.M.M. expressed LASV GPC and antibodies for structural studies. T.B. and R.R. performed phylogenetic analysis. E.G. and N.C.M. performed cell-surface residence analysis. R.F., M.H., and D.C. Drummond designed the animal study and the mRNA-LNP immunogens. J.R. and K.M. provided ARN inhibitors. S.D.S., L. Serebryannyy, and D.C. Douek performed the lentivirus-based neutralization assay. T.S. and Y.T. prepared grids for cryo-EM data collection. Y.Y. performed cell-surface ELISA screening of LASV GPC constructs. B.Z. provided antibodies and assisted with construct design. Y.G. performed structural and bioinformatic analysis. Z.S. performed the statistical analysis. P.D.K. and T.Z. co-headed the overall study. All authors approved the final version of the manuscript.

## Methods

### Biosafety and biosecurity

All experiments were approved by the Institutional Biosafety Committees of the collaborating institutions and were conducted in compliance with NIH biosafety guidelines. This study focused on developing vaccine antigens for LASV, a highly pathogenic virus for which no vaccine is approved. To measure neutralization activity in serum elicited by the candidate vaccine antigens, we utilized lentiviral particles or VSV-deltaG particles pseudotyped with the Lassa virus GPC. These viral particles are not fully replication competent (they can only undergo a single round of cell entry), providing a safe way to study neutralization directed at the LASV GPC using biosafety level 2 (BSL-2) practices and facilities.

The specificity of candidate vaccine immune sera was evaluated by pseudovirus deep mutational scanning. This system employs lentiviral particles pseudotyped with mutants of the LASV GPC mutants at BSL-2 using approaches approved by the Fred Hutchinson Cancer Center Institutional Biosafety Committee. Because the lentiviral particles encode no proteins other than GPC, they can only undergo a single round of cell entry and are incapable of causing disease.

Our experiments measure how individual GPC mutations affect neutralization by sera elicited by candidate vaccine antigens. This approach does not pose a biosecurity risk because it does not identify mutations sufficient to allow replication of LASV in an immune host. The LASV GPC is already highly variable in nature (eg, natural strains have GPC protein sequences that differ by up to ∼10%, including variation at key sites such as 126 or 229 where we measure mutations to affect neutralization). Instead, these experiments help characterize new vaccine antigens that elicit higher neutralizing titers; any vaccine will already need to have breadth against diverse GPCs to be effective against the range of natural Lassa strains.

### Immunogen design

Designs were based on Lassa GPC glycoprotein cryo-EM structure (PDB ID 7PUY) ^11^. In total, we designed over 100 constructs, including variants with cavity-filling mutations, novel disulfide bonds, helix-disrupting proline mutation, and others, in the SSP, at the cleavage site, and elsewhere in the GPC. Unfortunately, many of these design (such as those with disulfides in the TM region) had to be discarded when the Lassa GPC cryo-EM structure was corrected (PDB ID 9MJ1) ^12^ to shift the sequence register of the stable signal peptide; only variants unaffected by this correction are shown in Fig. 2 and Extended Data Table 1.

### Assessment of cell surface expression and surface residence time

The assessment of the antigenicity of the Lassa GPC membrane constructs was done with living cell-based ELISA. In brief, log-phase HEK 293T cells were seeded 24 h before transfection in collagen–fibronectin-coated 96-well plates (ABI Scientific, VA, USA) at 2 × 10 cells/mL in Optimized Adherent Cell Expression Medium and incubated at 37 °C with 5% CO_2_. Immediately before transfection. DNA–TrueFect-Max complexes were prepared by combining plasmid DNA and TrueFect-Max reagent (United BioSystems, VA, USA) in Opti-MEM (Thermo Fisher Scientific, CA, USA), incubating for 15 min at room temperature, and adding the complexes to each well. At 26 h post-transfection, antigen expression was assessed by live-cell ELISA. Cells were incubated with primary human IgG antibody (12 μg/mL) for 40 min at 37 °C, washed once, and then incubated with HRP-conjugated goat anti-human IgG (Jackson ImmunoResearch, PA, USA; 1:10,000) for 20 min at 37 °C. Wells were washed twice with expression medium and once with PBS, and signal was developed with TMB substrate (BioFX, SurModics, MN, USA) for 15 min at room temperature. Reactions were stopped with 0.5 N H SO, and absorbance was measured at 450 nm. OD values were normalized prior to analysis, and all samples were tested in duplicate.

For cell surface residence time experiments, ExpiHEK293 cells were transfected with constructs expressing LASV GPC (WT or 2W) IRES GFP, or an LCMV GFP fusion protein (negative control for Ab binding), co-expressed with SKI enzyme. At 1, 3, and 5.5 days post transfection cells were harvested and diluted two fold in 1x PBS 0.2% BSA, pH 7.4. 45 μL of cells were then added to 96 well plates (Thermo Scientific 262162), and 5 μL of LASV antibody at 10x desired concentration protein diluted in 1x PBS 0.2% BSA at 10 times the desired concentration was added. 96 well plates were then incubated on an Elexa E5 Platform Shaker (New Brunswick Scientific) for 45 minutes at room temperature. Cells were then washed two times by centrifuging and removing supernatant, and then incubated with an anti-human secondary antibody (ThermoFisher, A-21247) diluted 1:300 in 1x PBS 0.2% BSA, and again incubated for 30 minutes shaking, washed 3 times, and then analyzed by flow cytometry on a Novocyte Quanteon (Agilent) or SH800S Cell Sorter (SONY). Gated live cells were sub-gated GFP-positive cells were sub-gated for Alexa-647. Analysis of flow data was done in FlowJo (FlowJo LLC).

### mRNA and lipid nanoparticles

The mRNA was codon optimized and prepared by Vernal Biosciences. All uridine nucleosides were substituted with N1-methyl-pseudouridine. To produce the mRNA, a synthetic gene encoding the mRNA sequence was cloned into a DNA plasmid. The synthetic gene was comprised of a 5’ untranslated region (UTR), a coding sequence, a 3’ UTR, and a poly(A) tail region of approximately 120 As. The plasmid was propagated and expanded in a culture of E. coli and then isolated from the clarified E. coli lysate via anion exchange chromatography. The purified plasmid was linearized using a type IIs restriction enzyme that cut at a site at the end of the poly(A) tail encoding region. That plasmid was then incubated in a buffer with nucleotide triphosphates, RNA polymerase, and RNase inhibitor. To stop the reaction, DNase I was added to digest the linear plasmid template. The uncapped RNA was then purified using chromatography and then incubated in another buffer with GTP, S-adenosylmethionine, a guanalyltransferase, 2’-O-methyltransferase, and RNase inhibitor. The capped mRNA was then purified using chromatography, buffer exchanged into water and filled into vials.

Stock solutions of each lipid were prepared. The ionizable lipid used in this work was 3-((S)-2,2-di((Z)-octadec-9-en-1-yl)-1,3-dioxolan-4-yl)-N,N-dimethylpropan-1-amine (KC3-OA). It was weighed out in 4 mL glass vials (Thermo B7999-2) and dissolved in ethanol (Sigma-Aldrich 200 proof, RNase free) to a final concentration of 10 mM. Other lipids including distearoylphosphatidylcholine (DSPC; Avanti Polar Lipids), dipalmitoylphosphatidylserine ammonium salt (DPPS-NH4), Cholesterol (Dishman) and methoxyPEG2000-dimyristoylglycerol (PEG-DMG; NOF Corporation) were weighed out and dissolved in ethanol to a concentration of 1 mM. DPPS-NH4 (Avanti Polar Lipids) was dissolved directly in ethanol and incorporated at room temperature along with the other lipid components.

All formulations had 5 mol % of the PC and PS component unless stated otherwise, 40.5 mol % of cholesterol, 1.5 mol % of PEG-DMG, 48 mol % of the ICL, and a constant N/P ratio of 5.25. The LNP formulation of KC3-OA/DPPC/DPPS/Chol/PEG-DMG (48/5/5/40.5/1.5 mol%), with an N/P of 5.25 contained 1575 nmol KC3-OA, 164.1 nmol DPPC, 164.1 nmol DPPS, 1296.1 nmol Cholesterol and 82 nmol PEG-DMG for every 100 μg of mRNA used. mRNA solutions were prepared by thawing frozen mRNA vials and diluting mRNA in 6.25 mM sodium acetate (pH 5.0) to a final concentration of 0.033 mg/mL.

To prepare LNPs, a NanoAssemblr Benchtop microfluidic device (from Precision Nanosystems) was used. If LNPs contained DSPS, the heating block accessory set to 70 °C was used, otherwise LNPs were mixed at room temperature. 3 mL of mRNA solution was loaded into a 3 mL disposable syringe (BD 309656) and 1 ml of lipid mixture in a 1 ml syringe (BD309659) and placed in the NanoAssemblr heating block for 4 min prior to mixing. LNP formation was achieved by pumping the liquid streams through a disposable microfluidics cassette at 3:1 aqueous: alcohol volume ratio at 6 mL/min mixing speed. After mixing, 3.6 mL of LNP mixture was collected, while the initial mixed volume of 0.35 mL and last 0.05 mL of mix was discarded. Ethanol was removed by buffer exchange using SpectraPor dialysis tubing (12-14k MWCO) in PBS (Cytivia, SH30256.01) or by sequential concentration and dilution using Amicon Ultra-4 centrifugal concentrators (10k MWCO, at 500 g). LNPs were exchanged into PBS, pH 7.4 and then 10 mM Tris, pH 7.4, 10% sucrose; concentrated to 20-50 μg/mL mRNA using an Amicon-Ultra 4 (100,000 MWCO) spin column; sterile filtered (Thermo Nalgene 0.2 um #720-1320) prior to freezing by immersion in liquid nitrogen for 5 min and long-term storage at -80 °C. The physicochemical properties of the four LNPs are shown in Extended Data Table 1.

### Guinea pig immunization

Guinea pigs were housed and cared for in accordance with local, state, federal, and institute policies in an American Association for Accreditation of Laboratory Animal Care-accredited facility at the Vaccine Research Center. All animal experiments were reviewed and approved by the Animal Care and Use Committee of the Vaccine Research Center, NIAID, NIH.

Six to eight-week-old female Hartley guinea pigs with body weights of >300 g were purchased from Charles River Laboratories (Wilmington, MA). For protein immunogen immunization, Carbopol 971PNF (Lubrizol, Wickliffe, OH) was used as an adjuvant, the 1% stock solution of adjuvant at pH 7.0 was diluted to 1:15 in PBS to achieve a final concentration of 0.067% before use. 25 μg of GPC trimer was resuspended with the diluted adjuvant to a final volume of 400 μL and injected intramuscularly via syringe into the inner thighs of the two hind legs. For the mRNA vaccine, a formulation containing 25 µg of mRNA with LNP in a final volume of 400 μL was injected intramuscularly via syringe into the inner thighs of the two hind legs. Blood was collected for serological analyses.

### Enzyme-linked immunosorbent assay (ELISA)

Costar High Binding Half-Area 96-well plates (Corning, Kennebunk, ME) were coated overnight at 4 °C with 50 μL Lassa-Jo-Fd-DS1sc-sig2 diluted in PBS at a concentration of 2 μg/mL. Between each of the following steps, plates were washed five times with PBS-T (PBS+0.05% Tween) and all steps were carried out at room temperature. Plates were blocked with 100 μL of buffer (5% skim milk in PBS) for 1 hour. Serum (1:100) or Fab (4 μg/mL) was serially diluted fivefold at seven points into buffer (5% skim milk in PBS), and 50 μL per well was incubated on plates for 1 hour at room temperature. 50 μL of Goat anti-guinea pig-HRP conjugated secondary antibody (Jackson ImmunoResearch, West Grove, PA) at 1:5000 dilution into buffer (5% skim milk in PBS) was added and incubated for 1 hour. Plates were developed with 50 μL of TMB substrate (SureBlue; KPL, Gaithersburg, MD) and stopped after 10 minutes with 50 μL of 1N sulfuric acid (Fisher Chemical, Fair Lawn, NJ). Sample ODs were measured at 450 nm (SpectraMax, Molecular Devices, San Jose, CA). The endpoint titer was defined as the reciprocal of the greatest dilution with an OD value above 0.1 (2 times average raw plate background).^53,54^

### VSV-backbone pseudovirus neutralization assessments

Neutralization assessments of plasma and antibodies were completed using a single-round infection assay with Vero-E6 target cells (ATCC CRL-1586). HEK293T cells were seeded 24 hours prior to transfection to achieve 80–90% confluency. Plasmids were prepared to encode for GPC of various LASV strains (Josiah, Togo, GA391, 803213, and AV) for pseudotyped particle production. Each strain had cells that were transfected with the appropriate plasmid using Lipofectamine 3000 (Thermo Fisher Scientific) according to the manufacturer’s instructions. After overnight incubation at 37°C with 5% CO_2_, the medium was replaced and cells were infected with luciferase-expressing VSV-G pseudovirus at a MOI of 3. Following 1 hour of infection at 37°C, cells were washed twice with 1X DPBS. Fresh culture medium (supplemented with fetal bovine serum and penicillin-streptomycin) was added, and cells were further incubated for 24 hours. The supernatant was collected, clarified by centrifugation at 2000 rpm for 10 minutes, and filtered through 0.45 μm polyethersulfone (PES) syringe filters. To neutralize residual VSV-G virions, I1-hybridoma supernatant was added at 20% of the collected volume. Clarified pseudovirus were aliquoted and stored at −80 °C for subsequent use.

Antibodies and sera samples were serially diluted 5-fold in triplicate and incubated with pseudovirus in 37°C with 5% CO_2_ for 1 hour. Vero-E6 cells were added at 3 x 10^4^ cells per well and incubated for 24 hours under the same conditions. Neutralization activity was quantified by measuring luciferase expression using the Firefly Luciferase Assay System (Promega). The 50% inhibitory concentration (IC50) or 50% inhibitory dilution (ID50) were defined as the antibody concentration or sera dilution that reduced relative luminescence units (RLU) by 50% compared to virus control wells (pseudovirus + cells) after subtracting background signal from cell control wells. All calculations were completed with nonlinear regression analysis in GraphPad Prism 10.

### Lentivirus-based pseudovirus assay

Neutralizing activity of plasma was also quantified using pseudotyped virions with a lentivirus backbone. Pseudovirions were produced by transient co-transfection of 293T/17 cells with backbone plasmid pCMV deltaR8.2, a firefly-luciferase-expressing plasmid, and a plasmid that expresses the LASV GPC from the Josiah strain (accession ID NP_694870.1). Plasma samples were serially diluted, then co-incubated with previously titrated pseudoviruses in cell-culture-treated flat-bottom microplates (Nunc) for 1 hour at 37°C in 5% CO2. 293T/17 cells were added, followed by incubation for 66-72 hours at 37°C in 5% CO2. BriteLite Plus luciferase reagent (Revvity) was added and luminescence was measured as relative light units (RLUs) using a SpectraMax Paradigm multi-mode microplate reader (Molecular Devices).

Neutralization percentage of the sample was determined by normalization of the test sample RLU to the RLU of virus and cell control wells with the following calculation: percentage = [(test wells – average of cell control wells) – (average of virus control wells – average cell control wells)] ÷ (average virus control wells – average cell control wells) × 100. The neutralization curve fit was generated on a NAB analysis module on the Labkey web-based server with five-parameter nonlinear regression.

### Phylogenetic analysis

For analysis of phylogenetic diversity, we obtained sequences from GenBank database between October 2022 and February 2025 using the following search query: (“Mammarenavirus lassaense”[Organism] OR Mammarenavirus lassaense[All Fields]) AND glycoprotein[All Fields]. Incomplete sequences were excluded from the analysis. A phylogenetic tree was constructed using the neighbor-joining method with Poisson-corrected distances, and branch support was assessed using 100 bootstrap replicates.^55^ The strains shown in red (Figure 2E) were selected to maximize sequence diversity. An updated version of the method is available as the R-package on CRAN: https://CRAN.R-project.org/package=VIProDesign.

### Cryo-EM structure determination

To express and purify the LASV GPC-Fab complex for single particle cryo-EM structure determination with added a C-terminal HIS tag to the expression construct, which we used to transfect expi293F cells with ExpiFectamine 293 followed by 4 days of culture (37 °C, 8% CO_2_, 125 rpm). Cells were harvested by centrifugation (4000 rpm, 20 min, 4 °C), resuspended in 20 mL of Homogenization Buffer (see below), and Dounce homogenized on ice for 5 minutes. Following 1-hour of rotation at 4 °C and a second 5-minute homogenization, the membranes were pelleted at 21,000 × g for 25 minutes. The pellet was solubilized in 20 mL of Solubilization Buffer overnight at 4 °C, then clarified at 220,000 × g for 1 hour. Concurrently, 50 µL of Protein A resin was equilibrated, loaded with 37.2D antibody to 25% of its maximum capacity for 1 hour, and washed. The clarified lysate was incubated with the antibody-loaded resin for 5 hours at 4 °C. The resin was then pelleted (500 × g, 5 min) and washed three times with 10 column volumes (CV) of Wash Buffer. On-column digestion was performed overnight at 4 °C utilizing 3 CV of Digestion Buffer containing HRV-3C protease. The eluted Fab-Lassa GPC complex was collected from the flow-through.

All buffers utilized a base of 20 mM Tris-HCl (pH 8.0), 4 µg/mL Aprotinin, and 7 µg/mL Pepstatin A. Additional components were formulated as follows: Homogenization Buffer included 100 µM MgCl, 15% (v/v) glycerol, and 50 µg/mL Leupeptin; Solubilization Buffer contained 150 mM NaCl, 15% glycerol, 2% (w/v) DDM, 0.2% (w/v) CHS, and 50 µg/mL Leupeptin; Equilibration Buffer included 150 mM NaCl, 15% glycerol, 1% DDM, and 0.2% CHS; Wash Buffer contained 150 mM NaCl, 0.3% glycerol, and 0.03% (w/v) LMNG; and Digestion Buffer included 150 mM NaCl, 0.3% glycerol, 0.03% LMNG, and 1 mM DTT.

For the structure of full length LASV GPC with the 2W mutation bound to 37.2D Fab, 3 μL of the purified complex was applied to ozone treated Quantifoil Au 200 R 2/2 grids covered with a monolayer of graphene oxide, made in-house by following a published protocol (Han et al, 2020). The sample was vitrified in liquid ethane using a Vitrobot Mark IV with a wait time of 30 s, a blot time of 3 s, and a blot force of 0. Cryo-EM data were collected on a Titan Krios operating at 300 keV, equipped with a K3 detector (Gatan) operating in counting mode. Data were acquired using EPU. The dose was fractionated over 50 raw frames.

Movie frames were aligned and dose-weighted^56^ using cryoSPARC 3.4;^57^ and CTF estimation, particle picking, 2D classifications, *ab initio* model generation, heterogeneous refinements, homogeneous 3D refinements and non-uniform refinement calculations were carried out using cryoSPARC 3.4.

### Atomic model building and refinement

For structural determination, models of the LASSA GPC (PDB 7PUY) and FAB 37.2D (PDB 7UOT) were docked into the cryo-EM density map using UCSF Chimera^58^ to build an initial model of the complex. The model was then manually rebuilt to the best fit into the density using Coot^59^ and refined using Phenix.^60^ Overall structures were evaluated using MolProbity.^61,62^ Protein interface calculations were performed using PISA.^63^ Structures were analyzed and figures were generated using PyMOL (Schrodinger; http://www.pymol.org) and UCSF ChimeraX.^64^ Final model statistics are summarized in Extended Data Table 2.

### Deep mutational scanning

To characterize the neutralizing response induced by different immunogens, we used pseudovirus deep mutational scanning of the Josiah Lassa GPC.^65,66^ This deep mutational scanning used previously described libraries encoding nearly all amino-acid mutations to Lassa GPC.^65^ Note that this deep mutational scanning uses pseudotyped lentiviral particles that can only undergo a single round of cell entry, and are therefore not fully infectious agents capable of causing disease—making them a safe way to study the impact of mutations to GPC at biosafety-level-2. Briefly, the GPC pseudovirus libraries were incubated with serum at concentrations that neutralized between 75% and 99% of the pseudovirus libraries for one hour at 37. After the pseudovirus and serum were incubated together, the pseudovirus mixture was used to infect 293T cells. Approximately 12 hours after infection, lentivirus genomes were extracted and prepped for Illumina sequencing. GPC variant escape was quantified using a biophysical model.^67^ The full analysis pipeline can be found here https://github.com/dms-vep/LASV_Josiah_GP_DMS_Columbia_VRC_sera in a GitHub repository. The measured escape values filtered using the default values in the interactive visualizations are available at https://github.com/dms-vep/LASV_Josiah_GP_DMS_Columbia_VRC_sera/tree/main/results/filtered_CSVs in CSV format.

### Quantification and statistical analysis

The statistical difference of ELISA responses between the animal groups was determined with two-tailed Mann-Whitney test. The statistical difference of neutralization titer between 2W group and wild-type group was determined with Mann-Whitney U test. Statistical analyses including linear regression, Mann-Whitney U test, and Pearson’s correlation as detailed in figure legends were all performed in R.

