## Supplemental Information for "Potent neutralizing responses elicited by a two-tryptophan-engineered Lassa virus vaccine"

**Supplementary Table 1 | Physicochemical properties and characterization of LNPs containing LASV GPC mRNAs. See also Figs. 1 and 2.**

| mRNA Construct | Group | Particle Size (nm) | PDI | E.E,%, Stdev | Zeta pH 5 | Zeta pH 7 |
| --- | --- | --- | --- | --- | --- | --- |
| Soluble RRRR | 1 | 104.3 | 0.12 | 88.3 ± 4.6 | 18.5 | 0.6 |
| Soluble RRLL | 2 | 97.4 | 0.11 | 89.0 ± 5.0 | 17.5 | -0.6 |
| Membrane RRRR | 3 | 112.9 | 0.17 | 86.3 ± 5.2 | 14.4 | 0.3 |
| Membrane RRLL | 4 | 110.1 | 0.17 | 86.9 ± 5.5 | 14.0 | -0.2 |

Particle size refers to the Z-Average particle size after freezing and thawing. Zeta refers to zeta potential measurements at either pH 5 or pH 7 in units of mV. mRNA encapsulation efficiency after freezing & thawing is referred to as (E.E,%).

**Supplementary Table 2 | Cryo-EM structure map and model statistics. See also Figs. 3 and 4.**

| | LASSA GPC 2W bound to 37.2D Fab<br>(EMD-78188)<br>(PDB 37HI) |
| --- | --- |
| **Data collection and processing** | |
| Magnification | 105000 |
| Voltage (kV) | 300 |
| Electron exposure ($e–/Å^2$) | 58 |
| Defocus range (μm) | .8-2 |
| Pixel size (Å) | 0.825 |
| Symmetry imposed | C3 |
| Initial particle images (no.) | 523461 |
| Final particle images (no.) | 99169 |
| Map resolution (Å) | 2.43 |
| FSC threshold | 0.143 |
| **Refinement** | |
| Initial model used (PDB code) | 7PUY |
| Model resolution (Å) | 2.49 |
| FSC threshold | 0.143 |
| Model composition | |
| Non-hydrogen atoms | 16561 |
| Protein residues | 1964 |
| Glycan residues | 77 |
| *B* factors ($Å^2$) | |
| **Protein** | 23.90 |
| **Glycans** | 30.00 |
| R.M.S. deviations | |
| Bond lengths (Å) | 0.013 |
| Bond angles (°) | 1.638 |
| Validation | |
| MolProbity score | 2.54 |
| Clashscore | 6.25 |
| Poor rotamers (%) | 8.66 |
| Ramachandran plot | |
| Favored (%) | 92.00 |
| Allowed (%) | 1.25 |
| Disallowed (%) | 6.76 |

| | Cell-surface ELISA titer | | | |
|---|---|---|---|---|
| **Construct (short name)** | **37.7H** | **19.7E** | **8.11G** | **8.9F** |
| V5W | 1.2632 | 0.8649 | 1.2523 | 1.3522 |
| F8W | 0.7139 | 0.8051 | 0.8022 | 0.9037 |
| V431W | 1.0851 | 0.8375 | 0.9947 | 1.1781 |
| F434W | 0.9421 | 0.9221 | 0.9991 | 1.3277 |
| H13P, K327P, D347P, L428P, F434W | 0.9273 | 0.9269 | 0.9842 | 0.8383 |
| H13P, K327P, D347P, L428P, V5W | 1.2458 | 0.9907 | 1.2452 | 1.1906 |
| V5W, F434W | 1.3688 | 0.7416 | 1.3254 | 1.3501 |
| H13P, K327P, D347P, L428P, V5W, F434W | 0.9256 | 0.9532 | 0.9366 | 0.8405 |
| V5W, F8W, V431W, F434W | 0.9838 | 0.8637 | 0.9086 | 1.309 |
| K327P, D347P | 1.1507 | 1.0095 | 1.0339 | 1.0132 |
| C41S, C53S, S56A, T58A, T59A | 0.6347 | 0.9021 | 0.5373 | 0.2329 |
| C41S, C53S | 1.0628 | 0.7988 | 0.9049 | 1.2199 |
| H13P, K327P, D347P, L428P | 0.8744 | 0.8248 | 0.8922 | 0.8772 |
| V5W, F434W_GG$^{\Delta R256RLL}$ | 1.161 | 0.9239 | 1.2109 | 1.247 |
| V5W, F434W_GGG$^{\Delta R256RLL}$ | 1.2937 | 1.01 | 1.3805 | 1.1683 |
| V5W, F434W_GGGG$^{\Delta R256RLL}$ | 1.1829 | 1.0441 | 1.3757 | 1.1944 |
| V5W, F434W_GGGGG$^{\Delta R256RLL}$ | 1.2469 | 0.9707 | 1.318 | 1.3177 |
| V5W, F434W_GGGGGG$^{\Delta R256RLL}$ | 1.2994 | 0.8092 | 1.3719 | 1.2445 |
| V5W, F434W_GGGGGGG$^{\Delta R256RLL}$ | 1.199 | 0.6899 | 1.3133 | 1.2705 |
| V5W, F434W_GGGGGGGG$^{\Delta R256RLL}$ | 1.1153 | 0.6605 | 1.3663 | 1.3455 |
| GG$^{\Delta R256RLL}$ | 1.0247 | 0.6532 | 0.8853 | 1.1964 |
| GGG$^{\Delta R256RLL}$ | 1.1017 | 0.8845 | 1.1773 | 1.3294 |
| GGGG$^{\Delta R256RLL}$ | 1.1872 | 0.9511 | 1.2402 | 1.3484 |
| GGGGG$^{\Delta R256RLL}$ | 1.1498 | 0.9995 | 1.2638 | 1.3057 |
| GGGGGG$^{\Delta R256RLL}$ | 1.1643 | 1.0559 | 1.2276 | 1.2658 |
| GGGGGGG$^{\Delta R256RLL}$ | 1.0145 | 0.8638 | 1.1236 | 1.2858 |
| GGGGGGGG$^{\Delta R256RLL}$ | 1.1125 | 0.6878 | 1.2543 | 1.281 |
| GGGGGGGGG$^{\Delta R256RLL}$ | 0.9992 | 0.7547 | 1.1792 | 1.2885 |
| T376V | 0.974 | 0.9282 | 1.251 | 1.3206 |
| L479F | 1.1671 | 0.8626 | 1.3336 | 1.3104 |
| R491F | 1.0979 | 0.9027 | 1.2979 | 1.179 |
| G484W | 1.1204 | 0.9541 | 1.3036 | 1.1846 |
| S135W | 0.994 | 0.9939 | 1.1917 | 0.2808 |
| L188F | 1.2042 | 0.9355 | 1.2677 | 1.1642 |
| K481N | 1.2243 | 0.9876 | 1.2557 | 1.2916 |
| S462T | 1.2144 | 0.7087 | 1.2225 | 0.1783 |
| K126Q | 1.1834 | 0.6896 | 1.1268 | 1.2426 |
| N90F | 1.0236 | 0.9363 | 1.1013 | 1.1936 |
| R257K | 1.1585 | 0.9627 | 1.2564 | 0.7876 |
| M472K | 1.0347 | 1.0113 | 1.0779 | 1.2871 |
| T48S | 1.118 | 0.9815 | 1.2201 | 1.2604 |
| M414L | 1.1277 | 0.9499 | 1.1865 | 1.3329 |
| Q405R | 1.1283 | 0.6045 | 1.3065 | 1.2711 |
| D273E | 1.259 | 0.7571 | 1.3228 | 1.2254 |
| V459I | 1.2458 | 0.6874 | 1.3061 | 1.1648 |
| T59S | 1.1157 | 0.866 | 1.276 | 1.1969 |
| K272N | 1.2698 | 0.9301 | 1.2694 | 1.2358 |
| L27C, S437C | 1.3432 | 1.0026 | 1.2639 | 1.3164 |
| IA201K | 1.2913 | 1.0833 | 1.3715 | 1.2588 |
| IA201R | 1.1354 | 0.9739 | 1.1191 | 1.162 |
| AA202Q | 0.9544 | 0.8765 | 0.9781 | 1.1481 |
| LA203K | 1.1902 | 0.6968 | 1.3197 | 1.2899 |
| LA203R | 1.1785 | 0.9555 | 1.2969 | 1.3243 |
| R379M | 1.1488 | 0.8291 | 1.3733 | 1.2272 |
| WT | 0.9502 | 0.7833 | 1.0688 | 1.2552 |

Lowest titer — Highest titer

**Supplementary Fig. 1 | Antigenic characterization of engineered Lassa GPC glycoprotein variants measured by cell surface ELISA. See also Fig. 2.**

**a** ELISA titers per week

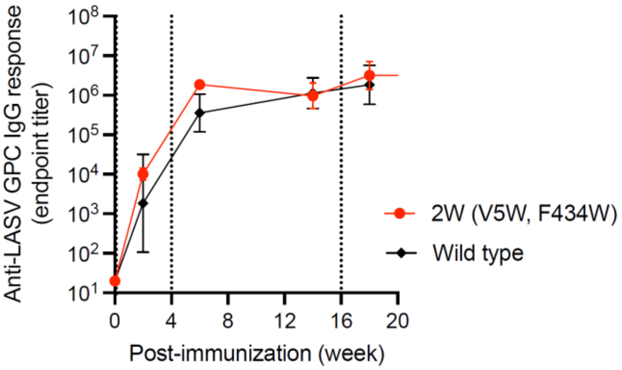


**b** Raw ELISA Data: $OD_{450}$ at week 2

| Dilution | 2W (V5W+F434W) | | | | | Wildtype | | | | |
|---|---|---|---|---|---|---|---|---|---|---|
| **20** | 3.25 | 3.24 | 3.11 | 3.21 | 3.24 | 2.73 | 3.45 | 2.72 | 2.23 | 2.14 |
| **100** | 3.12 | 3.18 | 2.77 | 3.17 | 3.12 | 1.4 | 3.2 | 0.22 | 0.63 | 0.45 |
| **500** | 1.88 | 2.29 | 1.17 | 2.56 | 2.27 | 0.5 | 2.27 | 0.06 | 0.14 | 0.09 |
| **2,500** | 0.57 | 0.93 | 0.26 | 0.78 | 0.61 | 0.16 | 0.97 | 0 | 0.01 | 0.01 |
| **12,500** | 0.12 | 0.20 | -0.02 | 0.13 | 0.08 | 0.14 | 0.25 | -0.01 | 0 | 0 |
| **62,500** | -0.02 | 0.00 | -0.02 | -0.02 | -0.06 | 0.03 | 0.09 | -0.01 | -0.01 | -0.01 |
| **312,500** | -0.01 | -0.08 | -0.08 | -0.08 | -0.08 | 0.08 | 0.07 | -0.01 | -0.01 | -0.01 |

**c** ELISA $OD_{450}$ at week 2 versus geometric mean ID50 neutralization at week 18

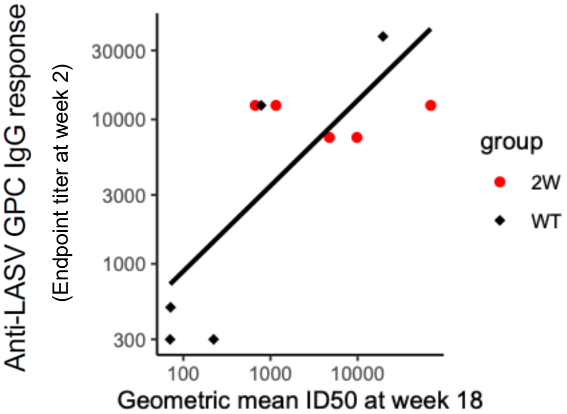


Pearson’s correlation:
$r^2=0.60$ $p=0.008$

Per group:
$r^2=0.03$ $p=0.77$
$r^2=0.82$ $p=0.03$

*Lassa GPC used for ELISA=Lassa-Jo_Fd-DS1sc-sig2

**d** Week 18 neutralization assessed with a lentivirus-based pseudovirus

| | V5W, F434W (2W) | Wild type |
|---|---|---|
| ID | Josiah | Josiah |
| 1 | 33237 | 742 |
| 2 | 1688 | 11980 |
| 3 | 495 | 151 |
| 4 | 34 | 77 |
| 5 | 11864 | 456 |

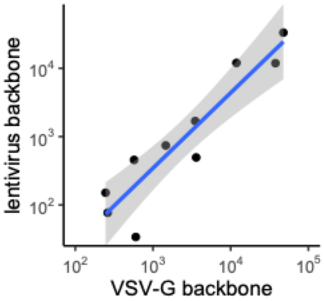


Pearson’s correlation:
$r^2=0.84$ $p=0.0001699$

**Supplementary Fig. 2 | ELISA data, lentivirus-pseudovirus data, and neutralization correlations. See also Fig. 2.** **a**, Longitudinal ELISA assessed against soluble prefusion-stabilized LASV GPC. **b**, Raw week 2 ELISA data. **c**, Correlation between ELISA at week 2 and neutralization at week 18. **d**, Week 18 sera neutralization assessed with lentivirus backbone and luciferase reporter (left), along with correlation with luciferase-expressing VSV-G pseudovirus data (right).

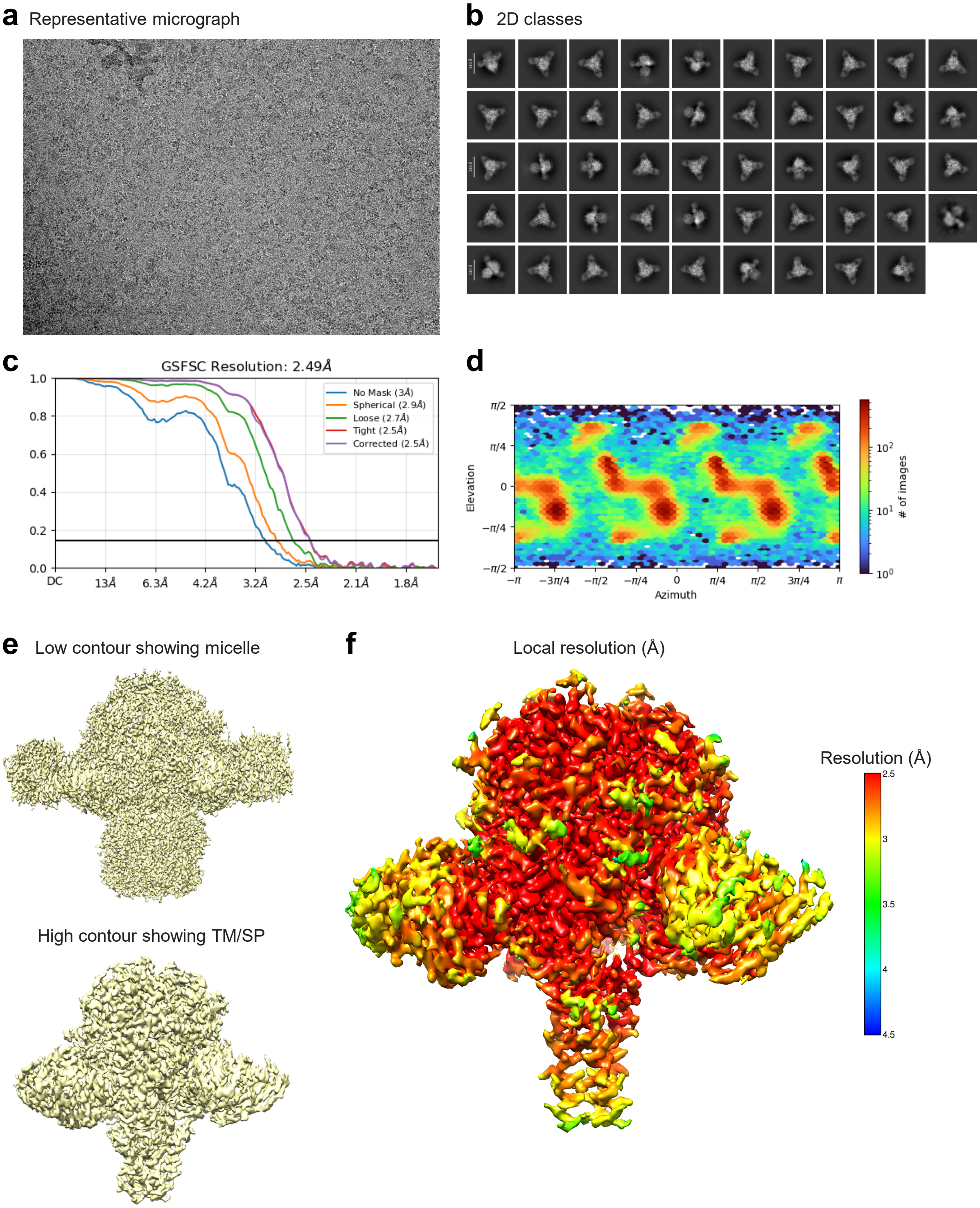


**Supplementary Fig. 3 | Cryo-EM validation. See also Figs. 3 and 4. a**, Representative micrographs of LASSA GPC 2W data set. **b**, Selected 2D classes showing top and side views of the LASSA 2W GPC. **c**, GSFSC resolution curves. **d**, Viewing distribution of LASSA 2W GPC EM map. **e**, Lassa GPC 2W EM volume shown at high and low contours to display micelle and TM/SSP region. **f**, Local resolution estimation of LASSA 2W GPC volume shown at low contour.

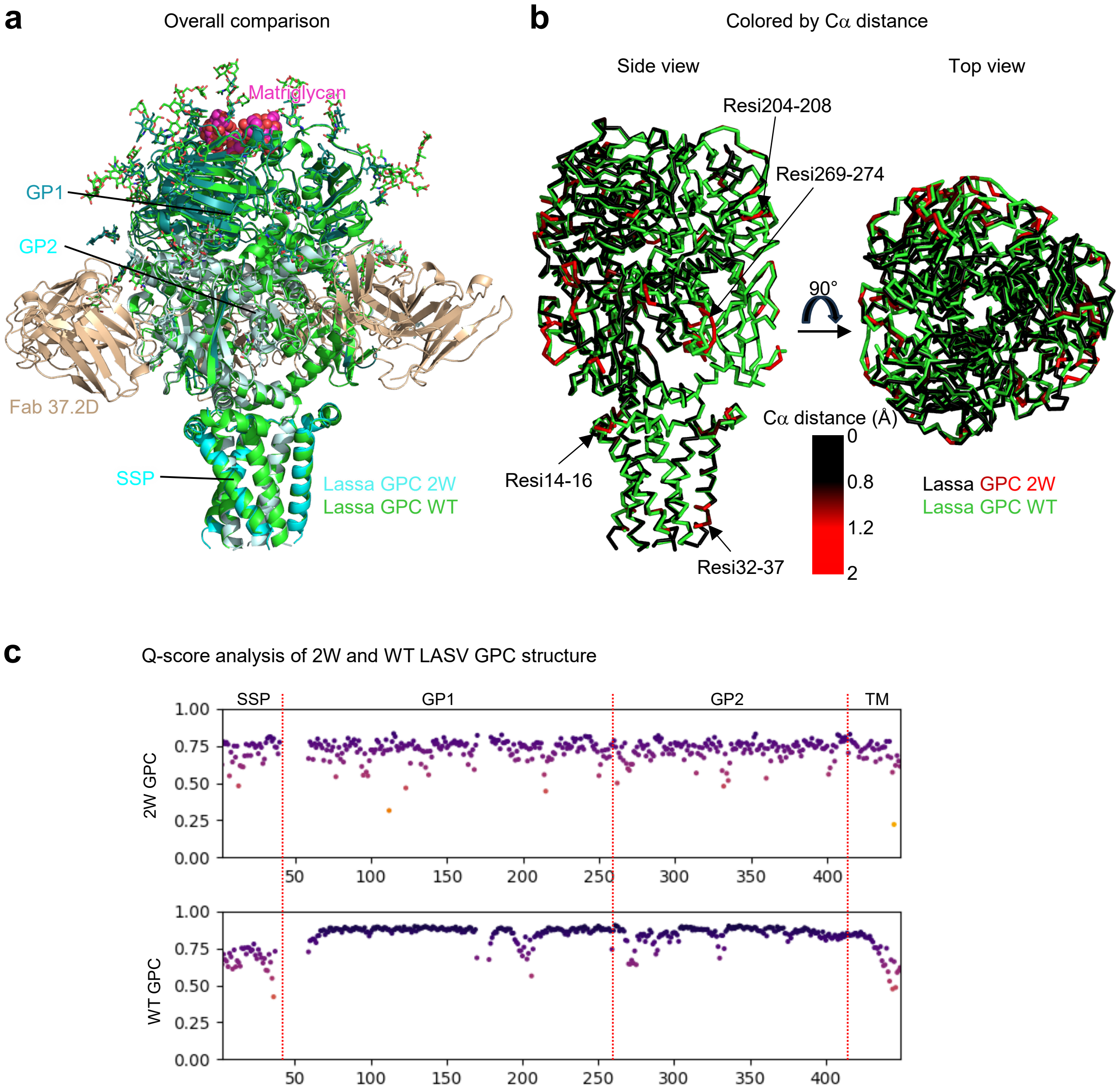


**Supplementary Fig. 4 | Structural movement of LASV GPC for 2W versus wildtype. See also Figs. 3 and 4. a**, Superposition of the structures of 2W LASV GPC versus wildtype. The 2W structure was determined with 37.2D Fab, while the wildtype structure was determined with matriglycan; both are shown in wheat and red, respectively. **b**, Root-mean-square differences (RMSDs) between 2W LASV GPC versus wildtype are mapped by color onto the ribbon structure of 2W GPC. The WT GPC showed in green. **c**, Q-scores for 2W and wildtype GPC structures.

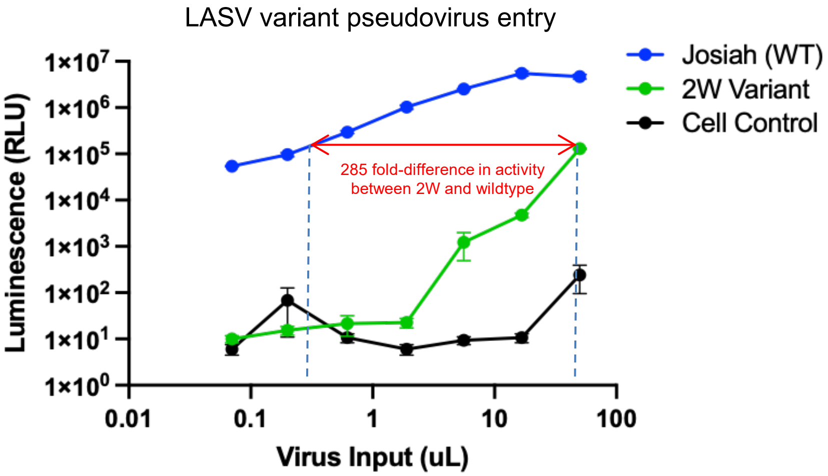


**Supplementary Fig. 5 | 2W-engineered LASV pseudovirus demonstrates reduced entry compared to Josiah LASV (wildtype). See also Fig. 5.** Pseudovirus entry was evaluated by luciferase-based luminescence assay. The viral input volume at which 2W variant reached maximal luminescence was compared to the Josiah (wildtype) input volume required to achieve equivalent luminescence.

**a** Experimental scheme

GPC binding to antibodies 37.7H ($3^O$ structure epitope) and 8.9F ($4^O$ structure epitope) was measured using secondary IF

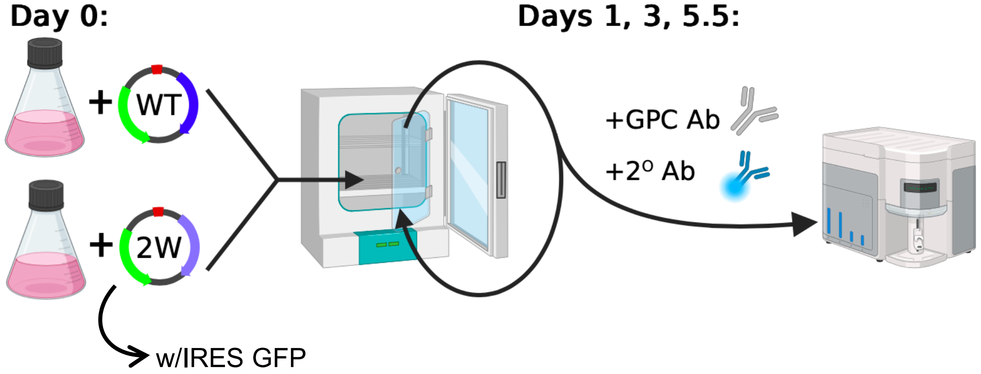


**b** AF647 gives antibody binding readout

Histograms of AF647 $2^O$ Ab fluorescence for (left) LCMV GPC, (middle) wildtype LASV GPC, and (right) 2W LASV GPC

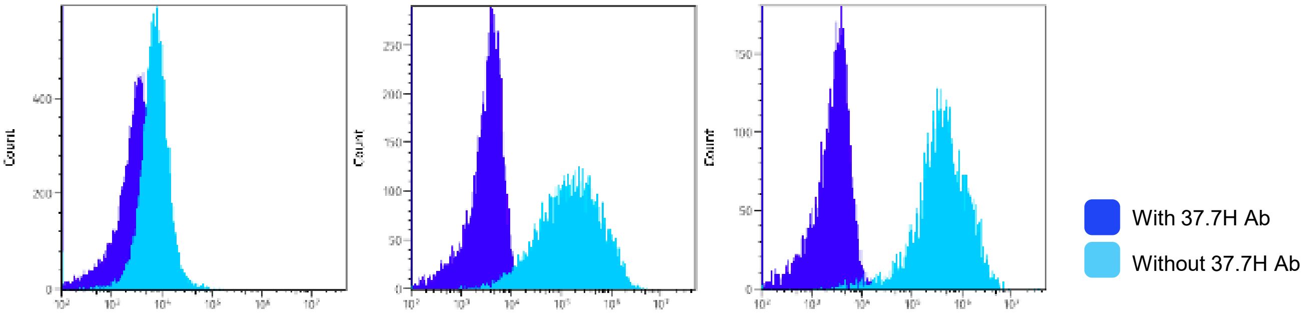


**c** No significant difference in surface residence over time between wildtype and 2W-engineered GPC

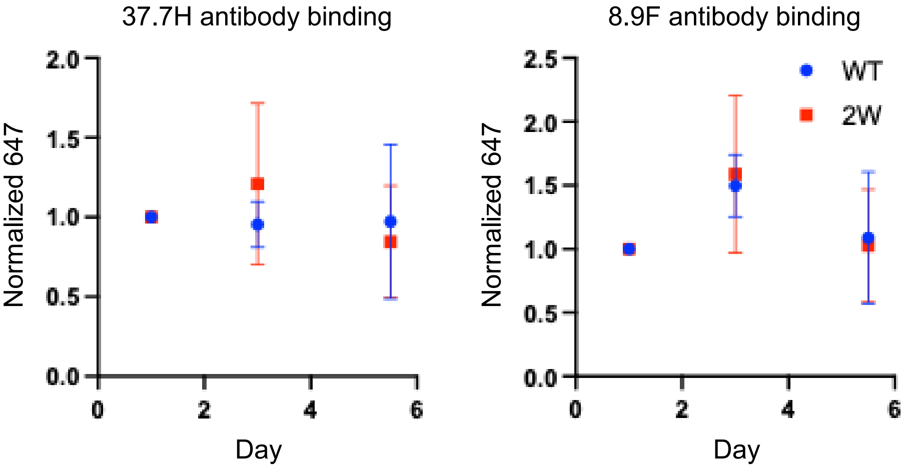


**Supplementary Fig. 6 | Surface expression of LASV 2W GPC matches that of wildtype, suggesting increased surface residence time does not explain immunogenicity. See also Fig. 5. a**, Experimental scheme: Following transient transfection of GPC variants, binding to antibodies GPC 37.7H ($3^O$ structure epitope) and 8.9F ($4^O$ structure epitope) was measured using secondary anti human antibody conjugated to an Alexa-647 fluorophore. **b**, Representative histograms of AF647 $2^O$ Ab fluorescence for antibody 37.7H binding to (left panel) LCMV GPC, (middle panel) Josiah WT LASV GPC, and (right panel) 2W Variant LASV GPC. **c**, Normalized Ab binding over time for 37.7H and 8.9F Ab, with no significant difference between WT and 2W GPCs.

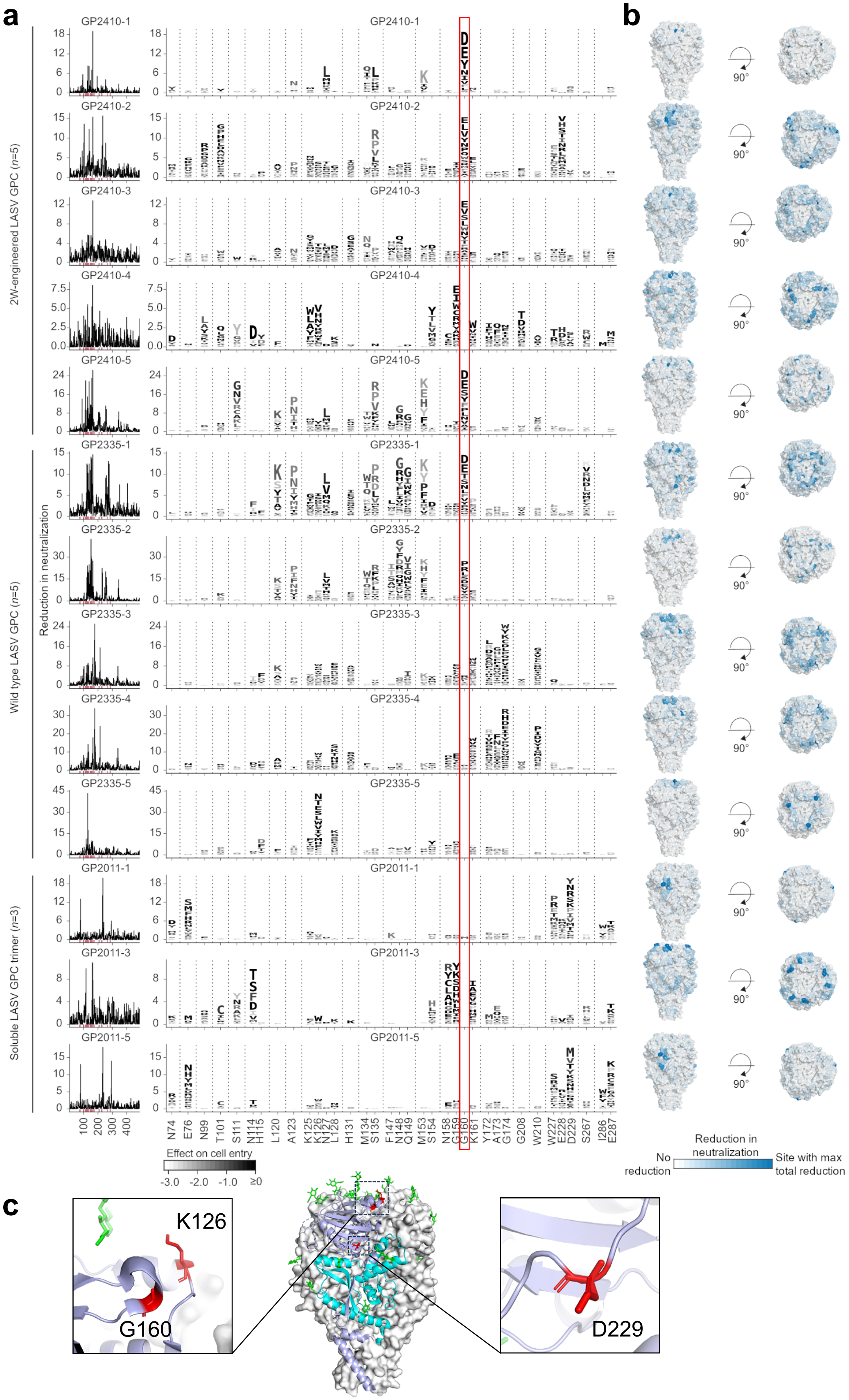



**Supplementary Fig. 7 | Reduction of neutralization by polyclonal guinea pig serum antibodies measured by pseudovirus deep mutational scanning. See also Fig. 6.** **a**, Sites in GPC where mutations reduce neutralization by polyclonal guinea pig serum antibodies elicited by different immunogens, as measured by pseudovirus deep mutational scanning. This plot is similar to Figure 5 except it shows each individual serum sample separately while Figure 5 shows averages across each immunogen group. To reiterate, line plots on the left show site summed reduction in neutralization caused by all mutations at each site. The logo plots at right show the effects of individual mutations at the sites that most strongly impact neutralization, with the height of each letter proportional to the reduction in neutralization caused by that mutation. Letters are colored by how the mutations affect GPC-mediated cell entry in the absence of antibody, with mutations that impair entry shown in lighter gray. See https://dms-vep.org/LASV_Josiah_GP_DMS_Columbia_VRC_sera/htmls/all_sera_faceted.html for an interactive version of this plot. Residue G160 highlighted with a red box. **b**, Surface representation of Lassa GPC (PDB: 7PUY) colored by site reduction in neutralization for each serum sample. Blue indicates the site with the most reduction, and white indicates sites with no reduction. **c**, Residues K126, G160, and D229, identified by deep mutational scanning, are shown as stick representations in the Lassa virus GPC trimer structure.

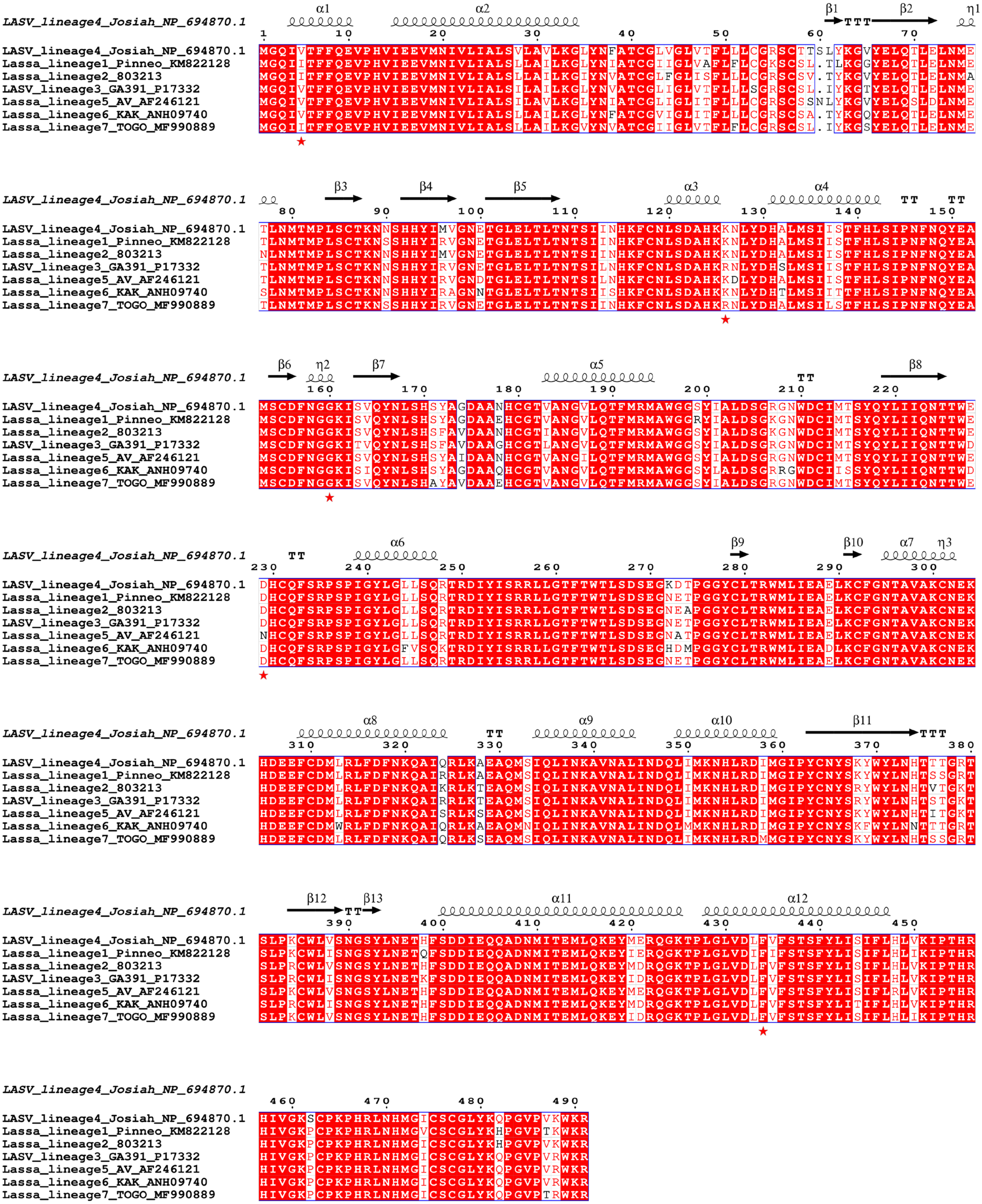


**Supplementary Fig. 8 | Sequences alignment of 7 lineages of Lassa GPC protein.** Sequences include Josiah, Pinneo, 803213, GA391, AV, KAK and TOGO strains. The 2W mutations and individual sites from deep mutational scanning are marked by red star below the GPC sequence.
